# Acute effects of psilocybin on serotonin-enriched functional connectivity in the human brain

**DOI:** 10.64898/2026.12.08.772457

**Authors:** Yifan Du, Guilai Zhan, Li Bao, Jinmei Qin, Yi Xu, Liangkai Sun, Kangcheng Wang, Zhipeng Cao

## Abstract

**Background:** Psilocybin alters sensory and association-cortex connectivity, but how these changes vary across serotonin-enriched networks and relate to subjective experience remains unclear.

**Methods:** Using normative PET maps for 5-HT2A, 5-HT1A, 5-HT1B and the serotonin transporter (5-HTT), we applied Receptor-Enriched Analysis of Functional Connectivity by Targets (REACT) to resting-state fMRI from 57 PsiConnect participants before and after open-label psilocybin (19 mg). We used mixed-effects models to assess regional changes and their associations with subjective ratings, and 104 meta-analytic topic maps to characterize their functional relevance. For external comparisons, we analyzed psilocybin and methylphenidate data from six participants in the Psilocybin Precision Functional Mapping (PPFM) study.

**Results:** Visual cortex showed bilateral increases in connectivity across all four serotonin-enriched maps. In parietal control and default mode regions, 5-HT2A-enriched connectivity decreased and 5-HTT-enriched connectivity increased. The 5-HT1A and 5-HTT maps correlated positively with visual and object-processing topics. The 5-HT2A map correlated positively with a force-related topic and negatively with language-related topics. Higher Anxious Ego Dissolution scores accompanied more positive 5-HT2A-enriched changes in 39 regions, predominantly in somatomotor and visual cortex (q = 0.0114–0.0492). Higher Ineffability scores on the Mystical Experience Questionnaire accompanied more positive 5-HTT-enriched changes in three regions (all q = 0.0379). For 5-HT2A and 5-HT1B, cross-cohort correspondence was stronger for psilocybin (r = 0.553, 0.655) than methylphenidate.

**Conclusions:** Psilocybin-related connectivity changes showed shared and differentiated serotonin-enriched patterns linked to functional anatomy and subjective experience. These findings advance a molecularly informed, systems-level understanding of connectivity patterns associated with the acute psychedelic experience.

## 1 Introduction

Psilocybin is a naturally occurring psychedelic that can alter perception, mood and the sense of self within hours [1, 2]. A psilocybin experience can include a sense of unity with one’s surroundings, a fear of losing control, or both [1, 3]. The intensity of the acute experience rises with plasma concentrations of psilocin and with occupancy of the serotonin 2A (5-HT2A) receptor in the brain [2]. Blocking 5-HT2A receptors with ketanserin attenuates the subjective effects of psilocybin [4]. Other serotonin receptors may contribute to particular effects. For example, pretreatment with the 5-HT1A partial agonist buspirone attenuates psilocybin-induced visual phenomena [5].

Neuroimaging has begun to examine how a change in serotonin signaling can reorganize brain systems involved in perception and cognition [6–9]. Early psilocybin studies found changes in the cingulate cortex and thalamus, and subsequent work identified reduced global connectivity in association cortex alongside increases in sensory regions [6, 8]. A separate study showed pronounced desynchronization in the default network [9], and a pooled analysis of psychedelic studies found increased coupling between specific sensory and association networks [7]. Studies using gene expression and positron emission tomography (PET) have related the spatial pattern of drug effects to serotonin anatomy [8, 10, 11]. These studies have characterized psilocybin-related changes in large-scale brain connectivity and their spatial relationships with serotonin distribution, but less is known about how regional connectivity enriched by different serotonin receptor and transporter distributions changes after psilocybin, and how these changes relate to subjective experience.

Receptor-Enriched Analysis of Functional Connectivity by Targets (REACT) estimates connectivity for each participant using a molecular map as a reference [12]. Within each scan, REACT uses a receptor or transporter PET template to derive a target-enriched time series from regional BOLD signals. It then estimates how each region’s BOLD signal covaries with that time series [12]. The PET template is common to all participants, but the time series and regional coupling estimates are individual. In the original MDMA study, mean connectivity changes appeared in 5-HT1A- and transporter-enriched maps, whereas regional 5-HT2A-enriched changes covaried with ratings of spiritual experience [12]. An LSD study likewise related changes in serotonergic and dopaminergic maps to different aspects of the experience [13]. To our knowledge, no published study has used REACT to examine how psilocybin acutely alters serotonin-enriched functional connectivity in humans, and how those changes relate to the experiences participants report.

Here we applied REACT to paired resting-state scans from 57 PsiConnect participants before and after psilocybin [14]. Our primary aim was to locate regional increases and decreases in connectivity associated with 5-HT2A, 5-HT1A, 5-HT1B, and the serotonin transporter (5-HTT). To interpret the resulting cortical patterns, we used functional decoding to compare them with topic maps derived from published neuroimaging studies. A secondary aim was to determine which regional changes varied across individuals with their ratings of mystical experience and other acute effects.

## 2 Methods

### 2.1 Study design and participants

We used PsiConnect (OpenNeuro ds006110, version 1.2.1) to examine changes in serotonin-enriched connectivity after psilocybin and then relate regional changes to subjective ratings [14]. The Psilocybin Precision Functional Mapping study (PPFM, OpenNeuro ds006072, version 1.2.0) provided an external comparison of cortical maps under psilocybin and methylphenidate [15]. Both datasets contain publicly available, de-identified resting-state functional magnetic resonance imaging (fMRI) data. All participants provided written informed consent in the original studies [9, 14]. The PsiConnect study was approved by the Monash University Human Research Ethics Committee [14, 16], and the PPFM study by the Washington University in St. Louis Institutional Review Board [9, 15].

PsiConnect used an open-label, within-participant design. Participants underwent resting-state fMRI before and after a 19-mg oral dose of psilocybin (see **Figure 1A**). The follow-up scan began approximately 80 min after dosing, with participants’ eyes closed [14, 16]. Participants were assigned to an 8-week mindfulness-training programme or a control group, with allocation balanced by age and self-reported gender. The programme was completed before baseline imaging [14, 16]. PPFM used a randomized crossover design with repeated baseline visits and separate drug sessions with psilocybin (25 mg) and methylphenidate (40 mg), which served as an active control [9, 15]. Imaging during drug sessions began approximately 60–90 min after dosing [9, 15].

**Figure 1.**
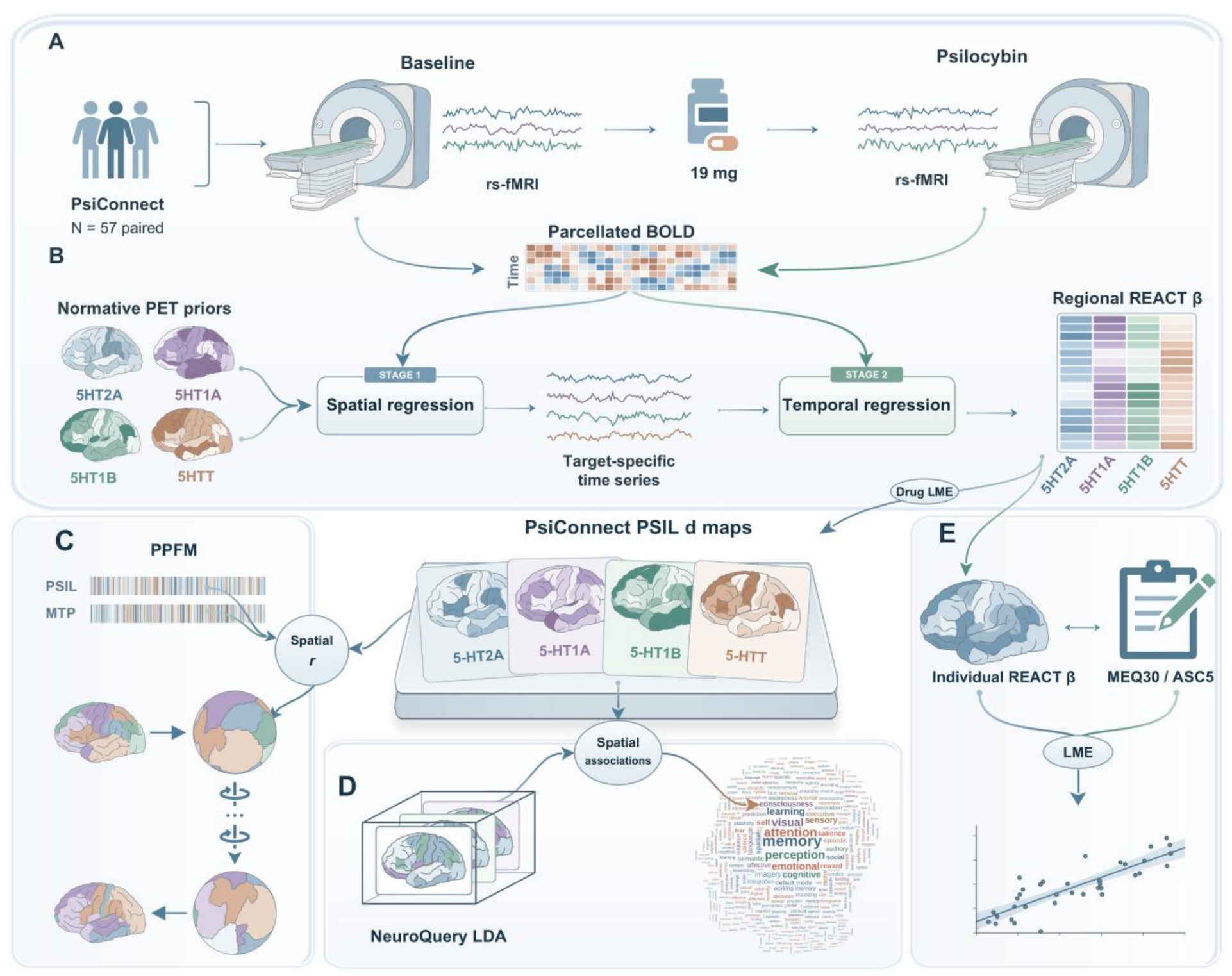
Study design and workflow for Receptor-Enriched Analysis of Functional Connectivity by Targets (REACT). (A) PsiConnect participants (n = 57) underwent resting-state fMRI at baseline and after 19 mg of oral psilocybin. (B) Four normative positron emission tomography (PET) templates (5-HT2A, 5-HT1A, 5-HT1B and 5-HTT) were analysed separately. A target-enriched time series was extracted from the regional BOLD signals using spatial regression. Temporal regression was then used to estimate the coupling between each region’s BOLD signal and the target-enriched time series. (C) To assess cross-cohort spatial correspondence, the PsiConnect psilocybin effect maps were compared with the psilocybin and methylphenidate effect maps from the Psilocybin Precision Functional Mapping (PPFM) study (six participants, 34 visits) using spatial correlations and spin permutation tests. (D) To characterize the functional associations of the cortical changes in PsiConnect, the effect maps were correlated with NeuroQuery latent Dirichlet allocation (LDA) topic maps. (E) Linear mixed-effects (LME) models were used to relate regional changes in PsiConnect to scores on the 30-item Mystical Experience Questionnaire (MEQ30) and the five-dimensional Altered States of Consciousness scale (ASC5).

Of the 65 participants in the PsiConnect dataset, 57 provided paired baseline and psilocybin scans (114 scans). Of the seven participants in PPFM, six provided 34 visits (22 baseline, six psilocybin and six methylphenidate), with one resting-state fMRI scan per visit (see Supplementary Methods and Supplementary Tables S1–S3 for selection criteria and exclusions). We estimated regional drug effects in both datasets. PsiConnect was then used for functional decoding and analyses of subjective experience, whereas PPFM was used for the external comparison of cortical effect maps (**Figure 1C**).

### 2.2 MRI acquisition and preprocessing

Resting-state fMRI was acquired using multiband, multi-echo echo-planar imaging on 3 T Siemens scanners: a Magnetom Skyra for PsiConnect (four echoes; TR = 0.910 s; 3.2-mm isotropic voxels) and a Prisma for PPFM (five echoes; TR = 1.761 s; 2-mm isotropic voxels) [9, 14–16]. PPFM participants fixated on a white crosshair during resting-state scans [9, 15]. We preprocessed both datasets with fMRIPrep 25.2.5 [17] and denoised multi-echo BOLD data in native functional space with tedana 26.0.3 [18]. AFNI 3dTproject 26.1.04 combined nuisance regression, 0.005-Hz high-pass filtering and volume censoring [19]. We removed non-steady-state volumes and those with framewise displacement (FD) > 0.30 mm [20]. Scans were retained if at least 65% of steady-state volumes and 300 s of usable data remained. Cleaned BOLD data were transformed to MNI152NLin2009cAsym space (Supplementary Methods).

### 2.3 Normative PET priors and brain parcellation

Previous pharmacological studies have shown that psilocin binds to several serotonin receptors, including 5-HT2A, 5-HT1A and 5-HT1B, and inhibits serotonin reuptake through the serotonin transporter (5-HTT) [21, 22]. Based on these findings and previous applications of REACT [12], we selected these four serotonergic targets for REACT analysis. Group-averaged positron emission tomography (PET) maps for these targets were obtained from the publicly available GitHub repository of Hansen et al. [23]. We used a single PET map for each of 5-HT2A ([¹¹C]Cimbi-36, n = 29 [24]), 5-HT1A ([¹¹C]WAY-100635, n = 35 [25]) and 5-HTT ([¹¹C]DASB, n = 100 [24]). For 5-HT1B, we used two [¹¹C]P943 maps from independent PET samples. One map was derived from 23 participants [25] and the other from 65 participants [26–32].

To prepare the PET maps for parcel-based REACT, we used an atlas comprising 200 cortical parcels from the Schaefer seven-network parcellation and 16 subcortical regions from the Tian scale-1 atlas, yielding 216 regions of interest (ROIs) [33, 34]. All five PET maps were registered to the MNI152NLin2009cAsym template using affine registration in ANTs. PET parcellation and BOLD time series extraction were performed using the combined atlas in this space (see Supplementary Methods for spatial alignment details). Regional PET values for the 216 ROIs were then extracted using the neuromaps toolbox [35]. Following Hansen et al. [23], we separately z-standardized the regional values of the two 5-HT1B maps across the 216 ROIs and combined them using sample-size weights of 23 and 65. Each of the four resulting target maps was then independently rescaled to 0–1 across the 216 ROIs. The resulting PET priors were used for REACT analysis in both PsiConnect and PPFM.

### 2.4 PET-informed REACT

To estimate connectivity enriched by each serotonin target, we fitted separate parcel-based REACT models for the four PET priors [12, 13, 36]. For each scan, we extracted regional BOLD time series by averaging the BOLD signal across voxels within each ROI. As shown in **Figure 1B**, in the first stage, the regional BOLD values at each time point were regressed on the PET template to obtain a target-enriched time series. In the second stage, this time series was z-standardized across time and used as a predictor of the BOLD time series in each region. The resulting 216 regression coefficients quantified the coupling of each region with the target-enriched time series and formed a REACT map for each target and scan (Supplementary Methods).

### 2.5 Drug effects and standardized effect sizes

For each target and ROI, linear mixed-effects models (LMEs) included condition as a categorical fixed effect, age, scan-level mean framewise displacement (MeanFD) and a participant-specific random intercept. Sex was available and included only in PPFM. We contrasted psilocybin with baseline in both datasets and methylphenidate with baseline in PPFM. Contrasts were tested using two-sided t tests with 95% confidence intervals. Benjamini–Hochberg false discovery rate (FDR) correction was applied across 216 regions per PET target and contrast (q < 0.05) [37]. Standardized effects (d) were model-estimated contrasts divided by the square root of summed participant random-intercept and residual variances [38]. Psilocybin–baseline maps from PsiConnect and PPFM and methylphenidate–baseline maps from PPFM supported spatial analyses. Principal component analysis (PCA) of four PsiConnect PET-target effect maps across 200 cortical parcels characterized shared and distinct patterns. Model specification, effect-size calculations and PCA details are provided in the Supplementary Methods.

### 2.6 Functional decoding with meta-analytic topic maps

To examine the functional associations of psilocybin-related connectivity changes, We selected the 104 functional topics from 200 NeuroQuery meta-analytic topic maps generated by latent Dirichlet allocation (LDA) and obtained from GRADEc [39, 40]. For each target, we correlated the standardized PsiConnect psilocybin-minus-baseline map with each topic map across 200 cortical parcels using Pearson’s r. To account for spatial autocorrelation, we performed 10,000 hemisphere-preserving spin permutations of the PsiConnect effect maps while keeping the topic maps fixed [41]. For each PET target, we constructed a null distribution using the maximum absolute correlation across the functional topics in each permutation and obtained two-sided family-wise error (FWE)-corrected P values. For each PET target, the results were visualized using word clouds based on topics with FWE-corrected P < 0.05. As functional topics may also contain anatomical, clinical and non-specific terms, we retained only words classified as functional by GRADEc for word cloud visualization (see Supplementary Methods for map parcellation, statistical calculations and word selection).

### 2.7 Associations with subjective experience

Brain–behaviour associations were examined in PsiConnect using post-psilocybin scores from the 30-item Mystical Experience Questionnaire (MEQ30; total score and four dimensions) and the five-dimensional Altered States of Consciousness scale (ASC5) [3, 14, 42]. We used the questionnaire scores provided in the PsiConnect dataset, which were reported on a 0–100 scale. MEQ30 scores were available for 57 participants, while ASC5 scores were available for 52–56 participants, depending on the dimension (see Supplementary Methods for measure definitions and sample sizes).

For each measure, target and ROI, a condition-by-score interaction tested whether psilocybin-minus-baseline REACT changes varied with subjective experience. Each participant’s post-psilocybin score was assigned to both scans. Models included age, MeanFD, meditation-training assignment and a participant-specific random intercept. Two-sided t tests with 95% confidence intervals and Benjamini–Hochberg correction across 216 ROIs per measure and target (q < 0.05) were used. MEQ30 total scores and 5-HT2A-enriched changes were examined at an exploratory threshold of q < 0.10 (Supplementary Methods).

### 2.8 External comparison of cortical effect maps

For each PET target, we correlated the PsiConnect psilocybin effect map with the corresponding PPFM psilocybin and methylphenidate maps across 200 cortical parcels using Pearson’s r. To account for spatial autocorrelation, we performed 10,000 hemisphere-preserving spin permutations using BrainSpace [41, 43]. In each permutation, the PsiConnect map was rotated while the two PPFM maps remained fixed. Two-sided P values for the spatial correlations were obtained from the corresponding spin permutation distributions.

We also tested whether the PsiConnect psilocybin map had a higher spatial correlation with the PPFM psilocybin map than with the PPFM methylphenidate map. The test statistic was the difference between the psilocybin and methylphenidate correlations (Δr = r_psilocybin_ − r_methylphenidate_). For each permutation, both correlations were recalculated using the same rotated PsiConnect map to obtain a null distribution of Δr. A one-sided permutation test assessed whether the observed Δr was larger than expected under the spatial null. A separate two-sided test considered differences in either direction. Empirical P values were calculated from the permutation distributions [44]. FDR correction was applied across the four targets separately for psilocybin correlations, methylphenidate correlations and each of the two Δr tests (Supplementary Methods).

## 3 Results

### 3.1 Regional changes in serotonin-enriched connectivity in PsiConnect

In PsiConnect, 5-HT2A-enriched connectivity decreased in bilateral parietal regions of the control and default mode networks and in a left parietal opercular parcel of the salience/ventral attention network. It increased in bilateral visual and somatomotor cortex, the left hippocampus and the right nucleus accumbens. The largest standardized 5-HT2A increase was in right visual cortex (P126, d = 0.751, β = 2.712, 95% CI 1.410 to 4.014, q = 0.0039), while the largest decrease was in left parietal control cortex (P77, d = −0.634, β = −1.585, 95% CI −2.320 to −0.851, q = 0.0039; Supplementary Tables S4 and S5).

In the 5-HT1A and 5-HT1B maps, connectivity increased in visual and somatomotor cortex bilaterally. In both hemispheres, 5-HT1A-enriched connectivity decreased in the nucleus accumbens and globus pallidus. The 5-HT1B map showed increases in the nucleus accumbens, hippocampus and posterior thalamus bilaterally, with its largest change in a left prefrontal parcel of the default mode network (P100, d = 0.955, β = 1.557, 95% CI 0.956 to 2.157, q < 0.001). The 5-HTT map showed increases in bilateral visual and parietal cortex and in left lateral prefrontal cortex, and a decrease in the right caudate (Figure 2a). In the same left parietal control parcel (P77) that showed the largest 5-HT2A decrease, 5-HTT-enriched connectivity increased (β = 1.489, 95% CI 0.866 to 2.113, q < 0.001).

**Figure 2.**
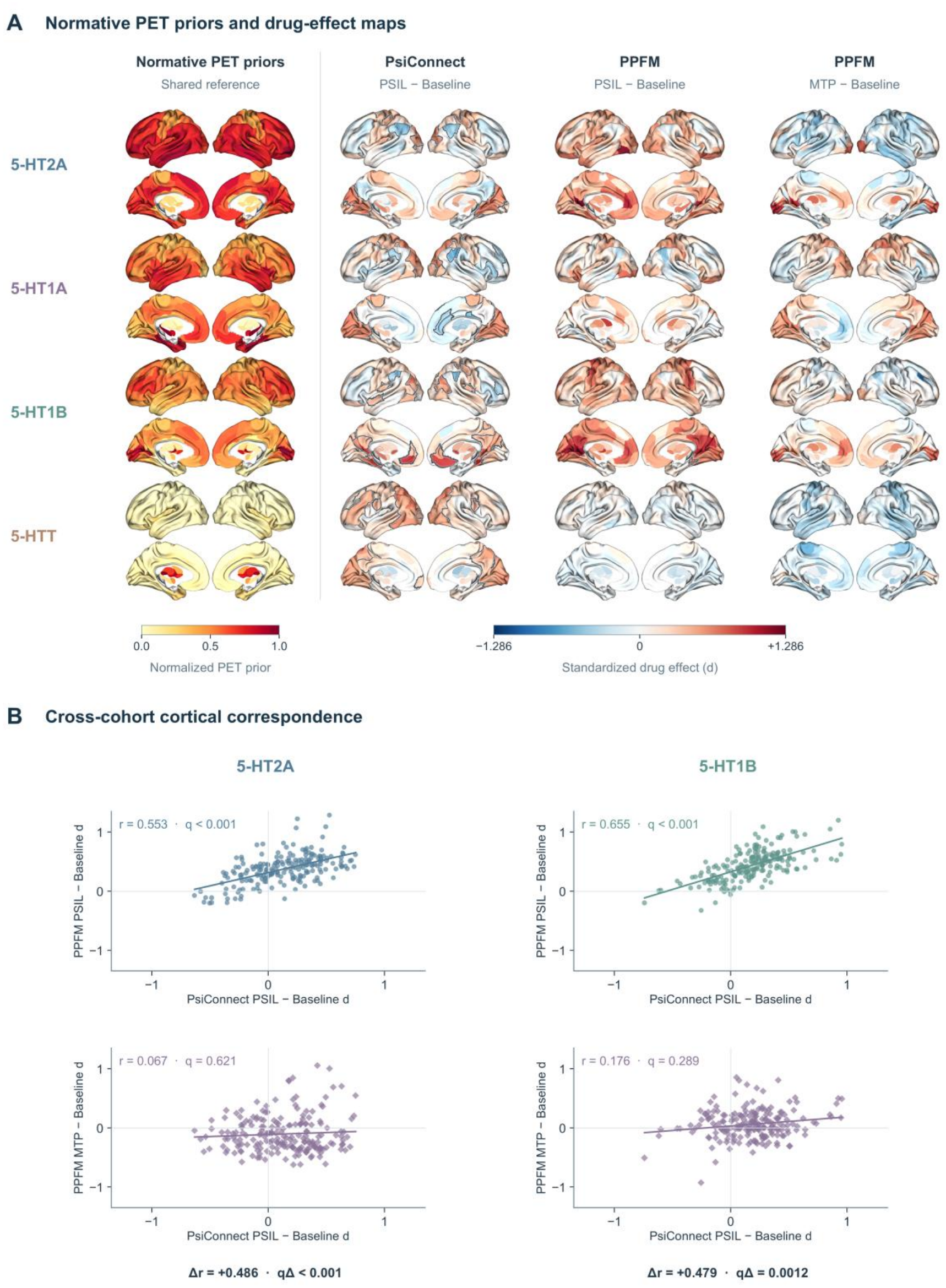
Regional changes in serotonin-enriched connectivity and comparison with PPFM. (A) Normative PET priors and standardized regional effect maps for 5-HT2A, 5-HT1A, 5-HT1B and 5-HTT. The PET priors were independently normalized to 0–1. Drug-effect maps show psilocybin-minus-baseline effects in PsiConnect and psilocybin-minus-baseline and methylphenidate-minus-baseline effects in PPFM. A common divergent scale represents standardized drug effects (d), with positive and negative values shown in red and blue, respectively. Maps display all regional effect values without significance thresholding, with outlines indicating regions significant after FDR correction (q < 0.05). (B) Cross-cohort correlations across 200 Schaefer cortical parcels for 5-HT2A and 5-HT1B. Each point represents one cortical parcel. The upper plots compare psilocybin effects across PsiConnect and PPFM; the lower plots compare PsiConnect psilocybin effects with PPFM methylphenidate effects. Pearson r values and Benjamini–Hochberg-adjusted spatial-null q values are shown. Δr denotes the correlation with PPFM psilocybin minus the correlation with PPFM methylphenidate, both using the corresponding PsiConnect psilocybin map. The qΔ values were obtained from paired one-sided spin permutation tests of Δr, with Benjamini–Hochberg FDR correction across the four PET targets. Spatial inference used 10,000 hemisphere-preserving Hungarian spin permutations (Supplementary Tables S6 and S7).

The four serotonin-enriched connectivity change maps showed varying degrees of spatial correlation across the 200 cortical parcels, with the strongest positive correlation between 5-HT1A and 5-HTT (r = 0.699) and a near-zero correlation between 5-HT2A and 5-HTT (r = −0.018; Supplementary Figure S1a). Supplementary analysis revealed that the first two principal components of these maps accounted for 86.64% of the spatial variance (Supplementary Figure S1c). The cortical 5-HT2A and 5-HT1B PET templates correlated at r = 0.474, and the corresponding effect maps correlated at r = 0.619 (Supplementary Figure S1a,b).

### 3.2 Functional decoding of the PsiConnect cortical maps

Across the four PET targets, we found 17 significant correlations involving 14 distinct functional topics (Figure 3 and Supplementary Table S8). Four were found for 5-HT2A, six for 5-HT1A, three for 5-HT1B and four for 5-HTT. The 5-HT2A effect map correlated positively with a force-related topic and negatively with language-related topics (Figure 3c). Both the 5-HT1A and 5-HTT cortical effect maps correlated positively with the same three visual topics, centred on visual processing and the fusiform gyrus (T072), objects and images (T157), and visual fixation and orientation (T183).

**Figure 3.**
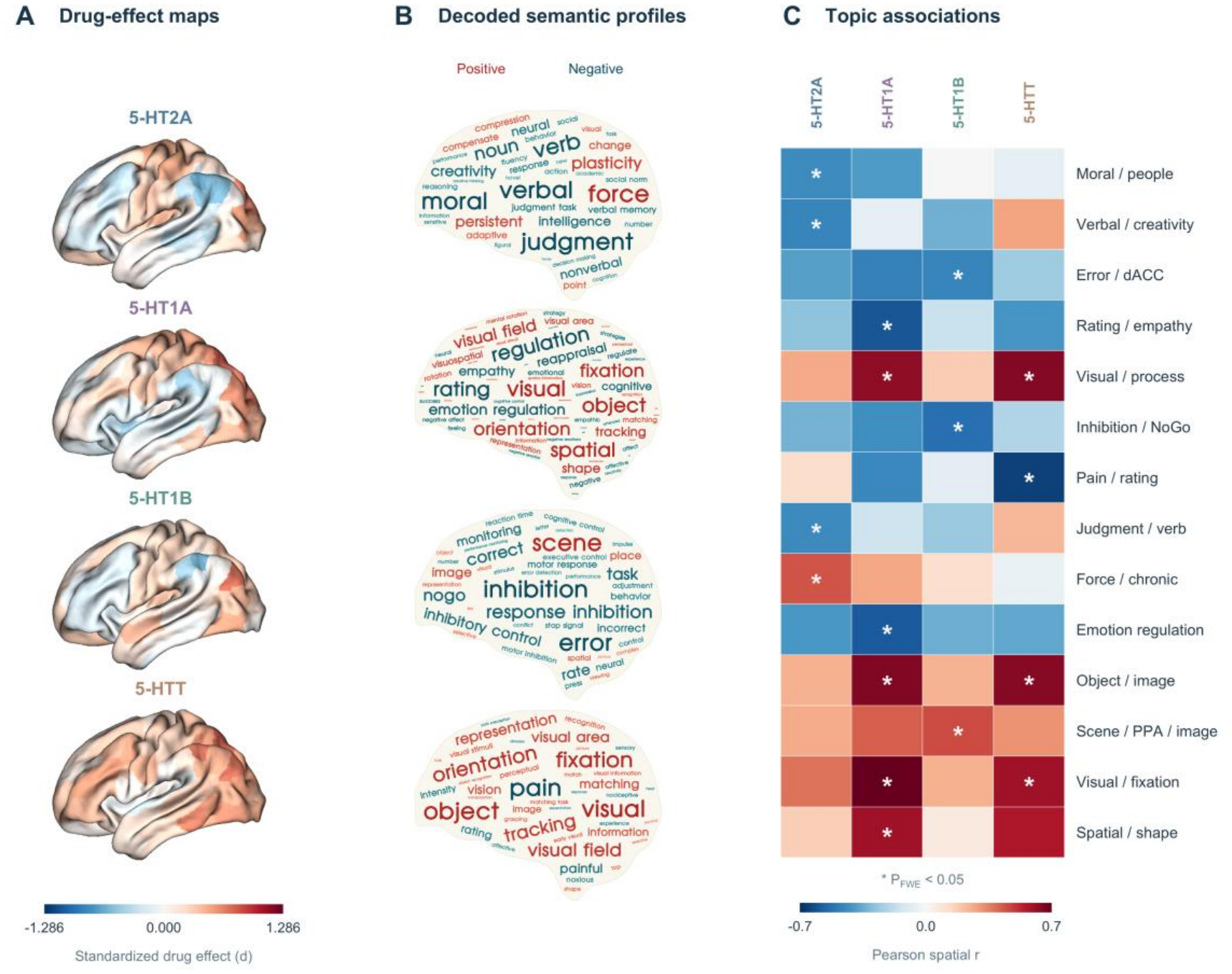
Functional annotation of the PsiConnect cortical effect maps. (A) Standardized cortical changes from baseline to psilocybin for the four PET targets in PsiConnect. (B) Word clouds display functional terms from NeuroQuery LDA topics with FWE-corrected P < 0.05 across the 104 Functional topics within each target. Red and teal denote positive and negative correlations. Word size combines the absolute spatial correlation with the normalized weight of the word within its topic. (C) The matrix shows Pearson correlations for the 14 topics with a significant association for at least one target. Colour gives the magnitude and direction of each correlation. Asterisks mark FWE-corrected P < 0.05. Correction used 10,000 spin permutations separately for each target.

The 5-HT1A map correlated most strongly with visual fixation and orientation (T183, r = 0.697, PFWE < 0.001). For the object/image topic (T157), the correlations were r = 0.647 in the 5-HT1A map (PFWE = 0.00710) and r = 0.636 in the 5-HTT map (PFWE = 0.00360). Negative correlations included emotion regulation and reappraisal for 5-HT1A (T147, r = −0.588, PFWE = 0.0373) and the pain-related topic for 5-HTT (T095, r = −0.653, PFWE = 0.00200). For 5-HT2A, the strongest positive correlation was with force/chronic/TBI (T111, r = 0.442, PFWE = 0.0333) and the strongest negative correlation was with verbal/creativity/intelligence (T026, r = −0.463, PFWE = 0.0146). For 5-HT1B, the strongest positive correlation was with scene/PPA/image (T169, r = 0.458, PFWE = 0.0375) and the strongest negative correlation was with inhibition/response inhibition/NoGo (T075, r = −0.530, P_FWE_ = 0.00310) (Supplementary Figure S2).

### 3.3 Regional connectivity changes and subjective experience in PsiConnect

Across the four PET targets and ten questionnaire measures, we found 42 brain–behaviour associations at q < 0.05 involving 41 distinct brain regions (Supplementary Tables S9 and S10). For MEQ30 total scores, negative associations with 5-HT2A-enriched connectivity changes were found in five left-hemisphere regions at an exploratory threshold of q < 0.10 (Supplementary Figure S3). Higher Ineffability scores were associated with more positive 5-HTT-enriched changes in three regions (Supplementary Figure S4). No significant associations were found for the remaining three MEQ30 subscales. Further details of the MEQ30 associations are provided in the Supplementary Results. For ASC5, higher Anxious Ego Dissolution scores were associated with more positive changes in 5-HT2A-enriched connectivity in 39 regions (n = 52, q = 0.0114–0.0492). These included 38 cortical parcels in the somatomotor, visual, dorsal attention, control and default mode networks, and the right posterior thalamus (P3, Figure 4a and Supplementary Figures S5–S9). Most of the cortical associations were located in the somatomotor (18 parcels) and visual (10 parcels) networks (Figure 4b). No significant associations were found for the remaining four ASC5 dimensions.

**Figure 4.**
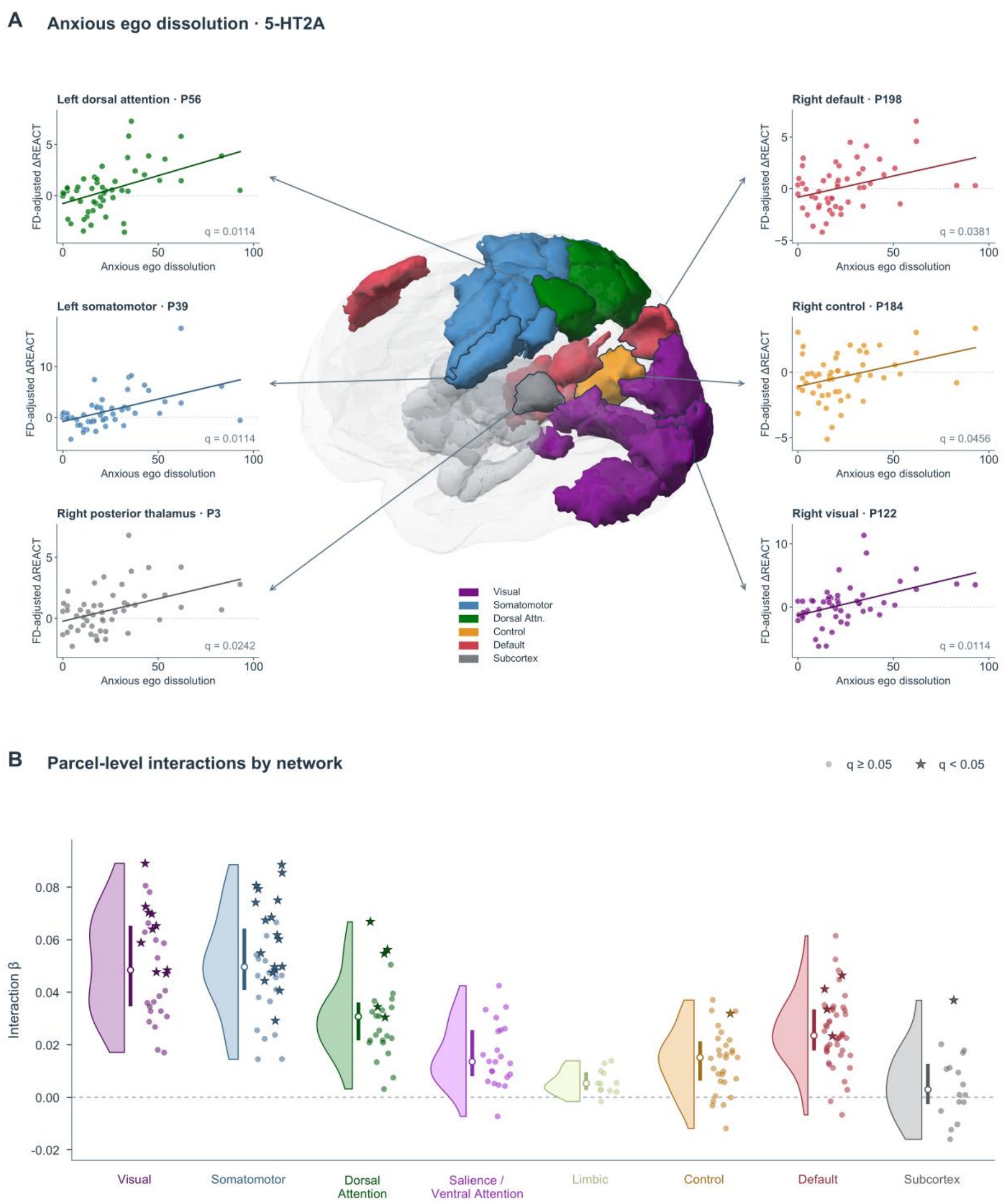
Regional changes in 5-HT2A-enriched connectivity associated with Anxious Ego Dissolution in PsiConnect (n = 52). (A) The 39 positive condition-by-score interactions with within-target, within-measure BH-FDR q < 0.05. Colours indicate Yeo network membership, with subcortical regions shown in grey. Six representative parcels were selected by the largest absolute t among significant parcels in each represented network or subcortical group: P39 (Somatomotor), P56 (Dorsal Attention), P122 (Visual), P184 (Control), P198 (Default) and P3 (Subcortex). Each scatter point represents a participant; axes show the 0–100 score and paired REACT change adjusted to the mean FD difference. Lines show the relationships implied by the fitted LME. (B) Half-violin distributions and points show interaction β for all 216 parcels by network. Short bars and white points show interquartile ranges and medians. Stars mark the 39 parcel-level q < 0.05 results. Network summaries are descriptive. Full significant results and participant plots are provided in Supplementary Table S10 and Figures S5–S9.

### 3.4 External comparison with psilocybin and methylphenidate in PPFM

For 5-HT2A and 5-HT1B, the PsiConnect psilocybin effect maps had higher spatial correlations with the corresponding psilocybin maps from PPFM than with the methylphenidate maps (psilocybin r = 0.553 and 0.655, Δr = 0.486 and 0.479, respectively; one-sided Δr q < 0.001 and q = 0.0012, respectively; Figure 2b). In PPFM, 5-HT1B-enriched connectivity increased significantly after psilocybin in a left posterior dorsal attention parcel (P47) and a right visual parcel (P118). No other significant regional effects were observed (Supplementary Tables S4 and S5). For 5-HT1A and 5-HTT, the PsiConnect psilocybin-effect maps were significantly correlated with the PPFM methylphenidate maps (5-HT1A: r = 0.594, q = 0.0160; 5-HTT: r = 0.278, q = 0.0398), whereas correlations with the PPFM psilocybin maps were not significant (5-HT1A: r = 0.163, q = 0.270; 5-HTT: r = −0.022, q = 0.909). However, the differences between these correlations were not significant in paired two-sided spatial-null tests (5-HT1A: Δr = −0.431, q = 0.138; 5-HTT: Δr = −0.301, q = 0.246; Supplementary Tables S6 and S7).

## 4 Discussion

In the present study, we used REACT with four serotonin PET templates to analyse resting-state fMRI from 57 participants before and after psilocybin. We found bilateral increases in visual cortex connectivity across all four serotonin-enriched maps. In parietal control and default mode regions, connectivity decreased for 5-HT2A and increased for 5-HTT. The 5-HT1A and 5-HTT effect maps shared positive associations with visual and object/image processing topics, whereas the 5-HT2A effect map correlated positively with a force-related topic and negatively with language-related topics. The 5-HT1B effect map was positively associated with a scene-related topic and negatively associated with response inhibition and error-related topics. Higher Anxious Ego Dissolution scores were associated with more positive 5-HT2A-enriched changes, predominantly in somatomotor and visual cortex, while higher Ineffability scores were associated with more positive 5-HTT-enriched changes. Exploratory analyses also linked higher MEQ30 total scores to more negative 5-HT2A-enriched changes in left-hemisphere association cortex.

After psilocybin, visual regions in both hemispheres coupled more strongly to all four serotonin-enriched signals. A previous study using PsiConnect data reported a decrease in average connectivity between occipital regions and the rest of the cortex [16]. By weighting regional activity according to each PET template, our REACT analysis identified which serotonin-enriched signals showed increased coupling with visual cortex after psilocybin. Across cortex, positive weights for all four maps in PC1 and positive 5-HT2A–5-HT1B correlations in both PET templates and effect maps suggest partly shared spatial organization (Supplementary Figure S1). A REACT study of LSD also found increased 5-HT2A-enriched connectivity in the right lateral occipital cortex [13]. Together, these findings suggest that enhanced coupling between visual cortex and serotonin-enriched functional networks may represent a convergent systems-level feature of serotonergic psychedelics such as psilocybin and LSD. This convergence is consistent with a shared serotonergic contribution to altered visual processing, although the specific receptor-enriched patterns may differ.

Parietal regions of the control and default mode networks showed reduced connectivity with the 5-HT2A-enriched signal after psilocybin. The broader 5-HT2A cortical pattern also converged with PPFM. The PsiConnect 5-HT2A and 5-HT1B maps both correlated more strongly with PPFM psilocybin than methylphenidate maps, supporting relative drug specificity against an active pharmacological control. Psilocin, the active metabolite of psilocybin, is a 5-HT2A receptor agonist, providing a pharmacological basis for considering these changes in relation to altered cortical dynamics [2]. In a human MEG study, modelling linked psilocybin-induced desynchronization in the posterior cingulate cortex to increased excitability of deep-layer pyramidal cells, which are rich in 5-HT2A receptors [45]. This provides a plausible route by which receptor stimulation could reduce coordinated population activity rather than simply increase functional connectivity. At the network level, precision imaging demonstrated reduced within-network correlations and diminished between-network segregation, with the largest changes in the default mode network [9]. Then, the parietal reductions observed here may reflect a reorganization of association-cortex activity that weakens its coupling to the 5-HT2A-enriched signal. The opposing parietal 5-HT2A and 5-HTT responses also align with their contrasting weights in PC2, while their cortical effect maps showed little overall spatial correlation. Together, PC1 and PC2 explained 86.64% of cortical spatial variance beyond spatial-null expectations, indicating shared and contrasting organization that may partly reflect template anatomy rather than independent molecular mechanisms.

Functional decoding provided a complementary perspective on these regional effects by relating the spatial patterns of serotonin-enriched connectivity changes to the functional organization of the cortex. Cortical regions more strongly associated with visual and object/image processing tended to show more positive 5-HT1A- and 5-HTT-enriched connectivity changes. This shared spatial pattern suggests a possible link to altered visual experience under psilocybin, and their shared functional associations suggest convergence in the cortical organization of the response. For 5-HT2A, the positive association with a force-related topic and negative associations with language-related topics suggest that the connectivity response varies across systems supporting sensorimotor and higher-order cognitive functions. This functional profile is also qualitatively consistent with our regional findings, where 5-HT2A-enriched connectivity increased in bilateral visual and somatomotor cortex and decreased in parietal regions of the control and default mode networks. The language-related associations thus provide a complementary functional perspective on the involvement of higher-order association cortex in the 5-HT2A-enriched response.

Higher Anxious Ego Dissolution scores accompanied more positive 5-HT2A-enriched changes in 39 regions, predominantly in somatomotor and visual cortex, with additional associations in dorsal attention, control and default mode regions and the right posterior thalamus. Prior psilocybin research related anxious and positively experienced ego dissolution to different regional glutamate profiles [46]. LSD-induced increases in thalamic–sensory connectivity were also blocked by ketanserin [47], providing a pharmacological context for the sensory–thalamic associations. Higher Ineffability scores accompanied more positive 5-HTT-enriched changes in left lateral prefrontal control cortex, the right temporal pole and a right temporal default mode parcel. Marginal associations between ineffability and lower claustrum BOLD amplitude have also been reported [48]. At the exploratory threshold, higher MEQ30 total scores accompanied more negative 5-HT2A-enriched changes in five left parietal and prefrontal regions (all q = 0.0959). This is consistent with evidence linking MEQ30 scores to whole-brain connectivity changes, predominantly in association cortex [9]. Together, these findings suggest that experiential associations may depend on both the location of connectivity changes and the dimension of experience assessed.

Several limitations should be considered when interpreting the findings. First, our analysis did not model drug-related changes in the haemodynamic response function (HRF) and assumed stable haemodynamic responses across conditions. Psilocybin can alter the human haemodynamic response, and animal experiments further show that psychedelics can alter neurovascular coupling [49]. Consequently, REACT changes may reflect both neural and vascular contributions. Second, we did not directly assess cognitive performance, so functional decoding identifies spatial associations with cognitive systems. Finally, the PET priors derivied from independent samples, without participant-specific measurements of receptor or transporter availability. Therefore, receptor-enriched connectivity cannot establish individual molecular engagement or receptor-specific causal mechanisms. Given PsiConnect’s open-label design and lack of a placebo or time-matched control, future blinded, placebo-controlled studies with time-matched assessments could help distinguish psilocybin-related connectivity changes from expectancy and session effects.

## 5. Conclusion

In the present study, we integrated resting-state fMRI with PET-derived serotonin templates to characterize acute psilocybin-related connectivity changes and their relationship to subjective experience. Psilocybin-related connectivity changes showed shared and differentiated serotonin-enriched patterns linked to functional anatomy and subjective experience. These findings advance a molecularly informed, systems-level understanding of connectivity patterns associated with the acute psychedelic experience.

## Data and code availability

The source imaging and behavioural data are publicly available on OpenNeuro. We used PsiConnect (ds006110, version 1.2.1; https://openneuro.org/datasets/ds006110/versions/1.2.1) and Psilocybin Precision Functional Mapping (ds006072, version 1.2.0; https://openneuro.org/datasets/ds006072/versions/1.2.0). The code used to perform the analyses and reproduce the results will be made available on GitHub upon acceptance of the manuscript.

## CRediT authorship contribution statement

Yifan Du: Writing – original draft, Formal analysis, Visualization. Guilai Zhan: Writing – original draft, Writing – review & editing, Funding acquisition. Li Bao: Writing – review & editing. Jinmei Qin: Writing – review & editing. Yi Xu: Writing – review & editing. Liangkai Sun: Writing – review & editing. Kangcheng Wang: Writing – review & editing, Resources. Zhipeng Cao: Conceptualization, Writing – review & editing, Supervision, Funding acquisition.

## Supporting information

Supplementary Information (Methods, Results, Tables S1-S10 and Figures S1-S9)

## Acknowledgement

ZC received support from the National Natural Science Foundation of China (Grant No. 32400925), the Key Medical Discipline Program of Shanghai Xuhui District (Grant No. SHXHZDXK202308), and the Medical Research Project of Shanghai Xuhui District (Grant No. SHXH202305/ SHXH202504). G.Z. received support from the Key Medical Discipline Program of Shanghai Xuhui District (Grant No. SHXHZDXK202308) and the Key Medical Research Project of Shanghai Xuhui District (Grant No. SHXH202401).

## Declaration of generative AI and AI-assisted technologies in the manuscript preparation process

During manuscript preparation, the authors used ChatGPT (OpenAI) to refine and proofread the text and broaden the literature search. The authors reviewed and edited all AI-generated content as needed and take full responsibility for the content of this publication.

