## Supplementary Information (Methods, Results, Tables S1-S10 and Figures S1-S9) for "Acute effects of psilocybin on serotonin-enriched functional connectivity in the human brain"

### Supplementary materials

#### Supplementary Methods

##### Sample selection and quality control

Sample selection is summarized in Supplementary Table S1. In PsiConnect, 65 participants were initially considered. After excluding three participants without a psilocybin resting-state scan, one participant with a psilocybin scan shorter than 300 s, and four participants whose psilocybin scans failed post-censoring quality criteria (with the corresponding baseline scans also excluded to preserve pairing), the final imaging sample comprised 57 baseline and 57 psilocybin scans.

In PPFM, one participant was excluded because both psilocybin resting-state acquisitions retained less than 65% of steady-state volumes. Other exclusions were due to interrupted fixation, drowsiness, movement-related notes, an RF flip-angle warning or inconsistent phase-encoding direction. The final sample comprised six participants and 34 visits (22 baseline, six psilocybin and six methylphenidate; Supplementary Tables S1–S3).

Volumes were censored for framewise displacement (FD) greater than 0.30 mm or a fMRIPrep non-steady-state flag [20]. The retained-volume fraction was calculated as the number of uncensored steady-state volumes divided by the total number of steady-state volumes. Retained acquisitions required a fraction of at least 0.65, at least 300 s of valid data and residual degrees of freedom greater than 20. The mean FD of each selected acquisition was included as a model covariate, expressed in millimetres.

##### Imaging inputs and regional estimates

PsiConnect data were acquired on a Siemens 3 T Magnetom Skyra scanner with a 32-channel head coil using multiband, multi-echo echo-planar imaging (TR = 0.910 s; TEs = 12.60, 29.23, 45.86 and 62.49 ms; multiband factor = 4; voxel size = 3.2 mm isotropic) [14, 16]. PPFM data were acquired on a Siemens 3 T Prisma scanner using multiband, multi-echo echo-planar imaging (TR = 1.761 s; TEs = 14.20, 38.93, 63.66, 88.39 and 113.12 ms; multiband factor = 6; voxel size = 2 mm isotropic) [9, 15].

Both datasets were preprocessed using fMRIPrep 25.2.5 [17]. Anatomical preprocessing used participant-specific T1w references and included bias-field correction, brain extraction, tissue segmentation and nonlinear spatial normalization to MNI152NLin2009cAsym. Functional preprocessing included BOLD-reference generation, head-motion and slice-timing correction, PEPOLAR-based susceptibility-distortion correction, and BOLD-to-anatomical registration. PsiConnect reused existing FreeSurfer 7.2 derivatives, whereas PPFM used FreeSurfer 7.3.2 anatomical reconstructions. The corrected echo-specific BOLD series were retained for multi-echo denoising.

Multi-echo denoising was performed separately for each acquisition in native functional space using standalone tedana 26.0.3 [18]. The four PsiConnect or five PPFM echoes were supplied with a corresponding brain mask. Voxel-wise T2* and S0 were estimated by nonlinear monoexponential fitting, followed by T2*-weighted optimal echo combination, principal component analysis, independent component analysis, and automated component classification. Components classified as non-BOLD noise were removed to obtain the denoised BOLD time series.

Further nuisance regression, detrending, temporal filtering and volume censoring were performed jointly on the original time axis using AFNI 3dTproject 26.1.04 [19]. The nuisance model comprised the Friston-24 motion expansion (six rigid-body motion parameters, their temporal derivatives and the squared terms of both) together with mean white-matter and cerebrospinal-fluid signals, yielding 26 regressors. Volume censoring followed the framewise displacement and non-steady-state criteria described under Sample selection and quality control. Constant and linear trends were removed, and high-pass filtering at 0.005 Hz was applied using the acquisition-specific TR.

After temporal cleaning, censored volumes were removed from the residual time series. The remaining volumes were transformed from native BOLD space to MNI152NLin2009cAsym using fMRIPrep-derived BOLD-to-T1w and T1w-to-MNI transformations, applied with ANTs using Lanczos-windowed sinc interpolation.

The combined atlas contained 200 Schaefer seven-network cortical parcels and 16 Tian scale-1 subcortical regions (216 ROIs) [33, 34]. Regional identifiers 1–16 corresponded to subcortical structures and 17–216 to cortical parcels, with 100 cortical parcels per hemisphere. Each of the five PET source maps was independently registered to the brain-masked MNI152NLin2009cAsym T1-weighted template using affine registration in ANTs (ANTsPy 0.6.3 [50, 51]). Registration was initialized with an identity transformation and optimized using Mattes mutual information with 32 histogram bins and 20% spatial sampling. A four-level multiresolution scheme was used, with maximum iterations of 2100, 1200, 1200 and 10, shrink factors of 6, 4, 2 and 1, and smoothing sigmas of 3, 2, 1 and 0. The estimated affine transformations were applied to the original PET maps using linear interpolation onto a 2-mm isotropic grid. Regional PET values were extracted using volume-based parcellation in the neuromaps toolbox [35], with background voxels excluded. Both PET parcellation and BOLD time series extraction used the combined atlas in MNI152NLin2009cAsym space.

The two 5-HT1B regional vectors were separately z-standardized across the 216 ROIs using population spatial standard deviations. They were then combined by sample-size weighting:

$$z_{5-HT1B} = \frac{23z_{23} + 65z_{65}}{88}$$

Each of the four resulting PET target vectors was independently min–max scaled to the range 0–1 across the 216 ROIs. This normalization retained the relative spatial distribution within each target but did not establish a common absolute binding scale across targets.

Before REACT estimation, the combined atlas was resampled to each acquisition's BOLD grid using nearest-neighbour interpolation. For each region, BOLD time series were obtained by averaging voxels with finite values at all retained time points and at least one nonzero value. Each PET target was modelled independently in both regression stages.

For each scan, let Y denote the T×R matrix of regional BOLD time series, where T is the number of retained time points and R=216. In Stage 1, the PET prior $p_k$ for target k was demeaned across regions. The BOLD matrix was also demeaned across regions at each time point, yielding $Y_s$. A target-enriched time series was then estimated by no-intercept spatial ordinary least-squares regression:

$$s_k = \frac{Y_s p_k}{p_k^T p_k}$$

The resulting time series $s_k$ was demeaned and divided by its population temporal standard deviation to obtain $z_k$. In Stage 2, each regional BOLD time series was demeaned across time, yielding $Y_t$. The standardized target-enriched time series was then used in no-intercept temporal ordinary least-squares regression:

$$\beta_k^T = \frac{z_k^T Y_t}{z_k^T z_k}$$

The resulting 216 coefficients formed the target-enriched REACT map for each scan and PET target.

#### Regional models and table conventions

Drug-related changes in regional REACT estimates were assessed separately for each PET target and ROI using linear mixed-effects models with a participant-specific random intercept. The models were specified as follows:

PsiConnect:

REACT ~ Condition + MeanFD + Age + (1 | SubID)

PPFM:

REACT ~ Condition + MeanFD + Age + Sex + (1 | SubID)

Condition was treated as a categorical fixed effect, with Baseline as the reference condition in both cohorts. MeanFD was the scan-level mean framewise displacement obtained from the corresponding fMRIPrep confounds, expressed in millimetres. Age was included in both cohorts, whereas Sex was included only in PPFM because participant-level sex information was unavailable in the PsiConnect data used here. The random intercept accounted for repeated acquisitions within participants. Models were fitted by maximum likelihood in MATLAB R2021a. Categorical predictors used reference-category coding, and the t tests used residual degrees of freedom.

The PsiConnect contrast was psilocybin minus baseline. The PPFM contrasts were psilocybin minus baseline and methylphenidate minus baseline. Contrast estimates were obtained from the fitted fixed-effect coefficients, with standard errors calculated using their covariance matrix. Statistical inference used two-sided t tests and 95% confidence intervals. For each target and contrast, P values were adjusted across 216 ROIs using the Benjamini–Hochberg false discovery rate procedure ($q < 0.05$ [37]). Models with random-intercept variance below $1 \times 10^{-10}$ were retained and flagged as boundary fits.

For subsequent spatial analyses, drug-effect contrasts were standardized using the model-estimated participant random-intercept and residual variance components:

$$d = \frac{contrast}{\sqrt{V_{participant} + V_{residual}}}$$

Here, contrast is the estimated drug contrast, and $V_{participant}$ and $V_{residual}$ are the estimated participant random-intercept and residual variances, respectively. Standardized effect maps were generated for the PsiConnect psilocybin-minus-baseline contrast and the PPFM psilocybin-minus-baseline and methylphenidate-minus-baseline contrasts.

#### Spatial correspondence and descriptive organization

For each PET target, the PsiConnect psilocybin-minus-baseline standardized effect map (d) was correlated with the corresponding PPFM psilocybin-minus-baseline and methylphenidate-minus-baseline maps across the 200 cortical parcels using Pearson's r.

Spatial-null distributions were generated from 10,000 hemisphere-preserving spin permutations using BrainSpace, with one-to-one parcel matching performed by the Hungarian algorithm [41, 43]. For each Conte69 spherical surface, vertex coordinates were normalized to unit length, and the vertex nearest the normalized within-parcel mean coordinate was selected as the parcel centre. A fixed random seed was used for the spin permutations. Hungarian matching was performed separately within the 100 parcels of each hemisphere, with the FreeSurfer convention determining the right-hemisphere rotation. The PsiConnect map was rotated while the two PPFM maps remained fixed. For each cross-cohort correlation, two-sided spatial-null inference compared the absolute observed Pearson coefficient with the absolute coefficients obtained under rotation.

To compare the two PPFM drug conditions, the difference in cross-cohort correlations was defined as:

$$\Delta r = r_{PSIL} - r_{MTP}$$

where $r_{PSIL}$ and $r_{MTP}$ represented the correlations of the PsiConnect psilocybin map with the PPFM psilocybin and methylphenidate maps, respectively. The same rotations of the PsiConnect map were used in both comparisons, and the null differences were calculated from paired null correlations. The one-sided test assessed whether $\Delta r$ was greater than expected under the spatial null, whereas the separate two-sided test used the absolute differences. Empirical P values were calculated as:

$$P_{spin} = \frac{h + 1}{10001}$$

where h was the number of null statistics at least as extreme as the observed statistic under the corresponding test direction [44]. Benjamini–Hochberg correction was applied across the four PET targets separately for the psilocybin and methylphenidate correlations and for each $\Delta r$ test direction.

The cross-target matrix describes Pearson correlations among 12 standardized drug-effect maps (d) across 200 cortical parcels. The maps comprise four targets for PsiConnect psilocybin, PPFM psilocybin and PPFM methylphenidate, all relative to baseline. A separate 4 × 4 matrix describes the four normative PET priors over the same cortical parcels. Both matrices are shown in Supplementary Figure S1a,b.

#### Principal component analysis

We used principal component analysis (PCA) to characterize shared spatial organization in the four PsiConnect psilocybin-minus-baseline standardized effect maps (d) [52]. The input matrix had 200 Schaefer cortical parcels as rows and four PET targets as columns. Each column was demeaned and divided by its population spatial standard deviation. Singular value decomposition yielded parcel scores, signed component weights and explained-variance ratios. We oriented PC1 so that its 5-HT1B weight was positive and PC2 so that its 5-HTT weight was positive. The component weights are the coefficients of the standardized target maps in each component. The score maps show the expression of each component across cortical parcels.

The spatial null reused the 10,000 hemisphere-preserving, one-to-one Hungarian spin mappings described above under Spatial correspondence and descriptive organization [41]. We kept the 5-HT2A map fixed and independently applied the precomputed spin mappings to the other three target maps. For each null realization, the four-target spatial correlation matrix was computed and its eigenvalues were converted to explained-variance proportions. The tests assessed whether the observed explained-variance proportions for PC1, PC2 and their sum were greater than expected under their respective spatial-null distributions. Empirical P values were $(h + 1) / 10,001$, where h counted null statistics at least as large as the observation. Holm correction was applied across the three tests for PC1, PC2 and their cumulative explained variance [53].

#### Meta-analytic functional decoding

The NeuroQuery-based LDA meta-analytic topic maps were obtained from GRADEc [39, 40]. The 200 topic maps in fsLR 32k space were averaged within Schaefer200 cortical parcels, yielding a 200-topic × 200-parcel reference matrix. We selected the 104 topics classified as Functional in the GRADEc resources. For each of the four PsiConnect psilocybin-minus-baseline standardized effect maps, Pearson correlations were calculated with the 104 topic maps across 200 cortical parcels.

Statistical significance was assessed using 10,000 hemisphere-preserving Hungarian spin permutations, following the spatial permutation procedure described above [41, 43]. The PsiConnect effect map was rotated while the topic maps remained fixed. For each permutation, the maximum absolute Pearson correlation across the 104 topics was recorded. For each observed target–topic correlation, the two-sided FWE-corrected P value was calculated as:

$$P_{FWE} = \frac{1 + h}{10001}$$

where h is the number of permutations for which the maximum absolute null correlation was at least as large as the absolute observed correlation [44]. Correction was performed separately across the 104 topics for each PET target.

For the word clouds in Figure 3b, we used the 40 highest-ranked words associated with each LDA topic with FWE-corrected $P < 0.05$. Although the spatial analyses were restricted to Functional topics, words within those topics were further filtered using the word-level classifications provided by GRADEc, retaining only Functional words. Within each PET target, repeated words were included only once, regardless of capitalization. Words appearing in both positively and negatively correlated topics were excluded from the word clouds to avoid assigning a single correlation direction to the same word. Each word's display weight was defined as the maximum product of the absolute topic correlation and the within-topic normalized LDA word weight across eligible source topics.

#### Brain–behaviour models

Brain–behaviour analyses in PsiConnect used MEQ30 and ASC5 scores from the post-psilocybin session [3, 14, 42]. The MEQ30 included a total score based on the mean of its 30 items and four dimensions: Mystical experience, Positive mood, Transcendence of time and space, and Ineffability. All five MEQ30 measures were available for 57 participants. The ASC5 dimensions were Oceanic Boundlessness ($n = 55$), Anxious Ego Dissolution ($n = 52$), Visionary Restructuralization ($n = 56$), Auditory Alterations ($n = 52$) and Vigilance Reduction ($n = 56$). We used the 0–100 questionnaire scores provided in the PsiConnect dataset and included participants with available scores for each measure, without imputation.

Each participant's post-psilocybin score was assigned to both baseline and psilocybin scan observations. Separate linear mixed-effects models were fitted for each questionnaire measure, PET target and ROI using the same model specification:

$$\text{REACT} \sim \text{Condition} * \text{Score} + \text{Age} + \text{Group} + \text{MeanFD} + (1 \mid \text{SubID})$$

Score represents the MEQ30 total score, one of its four dimensions, or one of the five ASC5 dimensions, entered separately in each model.

Condition (Baseline or Psilocybin) and Group (Control or Meditation) were categorical fixed effects, with Baseline and Control as their respective reference categories. The models also included Age, scan-level MeanFD and a participant-specific random intercept. Models were fitted by maximum likelihood using reference dummy coding. Behavioural scores were entered on their original 0–100 scale without centring. The condition-by-score interaction was the effect of interest, estimating how the psilocybin-minus-baseline REACT difference varied per one-point increase in subjective-experience score.

Interaction coefficients were assessed using two-sided t tests with residual degrees of freedom and 95% confidence intervals. For each behavioural measure and PET target, P values were adjusted across 216 ROIs using the Benjamini–Hochberg false discovery rate procedure ($q < 0.05$). The 10 behavioural measures and four PET targets yielded 40 separate correction families. An exploratory threshold of $q < 0.10$ was also used to examine associations between MEQ30 total scores and 5-HT2A-enriched connectivity changes.

#### Representative topic maps and participant scatter plots

Representative topic maps for Supplementary Figure S2 were selected from associations with FWE-corrected $P < 0.05$. Within each PET target and correlation direction, the Functional topic with the largest absolute Pearson correlation was selected. The topic maps were displayed using their original LDA values on a common colour scale. Correlation direction was defined by the association with the corresponding PsiConnect standardized effect map.

For the scatter plots in Figure 4a and Supplementary Figures S3–S9, we adjusted each participant's paired REACT change for head motion by subtracting the fitted MeanFD coefficient multiplied by the difference between the participant's paired MeanFD change and the sample mean MeanFD change. Fitted LME coefficients were used to calculate the condition contrast at each questionnaire score, with the MeanFD change set to the sample mean.

Regional condition-by-score interaction coefficients were grouped according to the seven Yeo cortical networks, with the 16 subcortical regions forming a separate group. Distributions of interaction coefficients across the 216 ROIs were displayed using raincloud plots, with medians and interquartile ranges shown for each group (Figure 4b and Supplementary Figure S3b).

### Supplementary Results

#### Cross-target spatial correspondence

Other positive correlations among the PsiConnect cortical effect maps included 5-HT2A–5-HT1A ($r = 0.566$), 5-HT1A–5-HT1B ($r = 0.394$) and 5-HT1B–5-HTT ($r = 0.114$). Among the normative PET priors, 5-HT1A and 5-HTT showed the strongest positive correlation ($r = 0.481$), whereas 5-HT1B and 5-HTT showed the strongest negative correlation ($r = -0.265$; Supplementary Figure S1a,b).

#### Shared spatial modes identified by PCA

PC1 explained 55.91% of the cortical variance and PC2 explained 30.73%, with a cumulative 86.64% (Supplementary Figure S1c). PC1 had positive weights for all four targets: 5-HT1A (0.602), 5-HT2A (0.512), 5-HT1B (0.483) and 5-HTT (0.377). PC2 had positive weights for 5-HTT (0.717) and 5-HT1A (0.291), and negative weights for 5-HT2A (−0.473) and 5-HT1B (−0.421). These weights describe the contributions of the four target maps to each spatial component.

The 95th percentiles of the spatial-null distributions were 41.41% for PC1, 30.22% for PC2 and 67.61% for their cumulative explained variance, all below the corresponding observed values. The explained variance of PC1, PC2 and their sum was significantly greater than expected under the spatial null (Holm-adjusted $P < 0.001$, $P = 0.0302$ and $P < 0.001$, respectively).

#### Additional functional decoding results

The word clouds contained 40, 70, 42 and 42 unique Functional terms for 5-HT2A, 5-HT1A, 5-HT1B and 5-HTT, respectively (Figure 3b). The numbers of terms from positively and negatively correlated topics were 9 and 31 for 5-HT2A, 35 and 35 for 5-HT1A, 12 and 30 for 5-HT1B, and 28 and 14 for 5-HTT. For 5-HT1B, an additional negative correlation was found with the error/dACC/correct topic (T027, $r = -0.461$, $P_{FWE} = 0.0346$; Supplementary Table S8).

#### Additional brain–behaviour associations

At an exploratory threshold of $q < 0.10$, higher MEQ30 total scores were associated with more negative changes in 5-HT2A-enriched connectivity in five left-hemisphere regions ($n = 57$, all $q = 0.0959$; Supplementary Figure S3). These included a parietal control parcel (P77), three lateral prefrontal control parcels (P82, P83 and P86) and a prefrontal default mode parcel (P103). The condition-by-score interaction coefficients ranged from −0.04473 to −0.04370 per score point. At P77, the interaction coefficient was $\beta = -0.04473$ (95% CI −0.07088 to −0.01857).

Higher Ineffability scores were associated with more positive 5-HTT-enriched connectivity changes in a left lateral prefrontal control parcel (P82, $\beta = 0.04171$, 95% CI 0.01862 to 0.06480), the right temporal pole (P179, $\beta = 0.01847$, 95% CI 0.00877 to 0.02817) and a right temporal default mode parcel (P202, $\beta = 0.02530$, 95% CI 0.01127 to 0.03933; $n = 57$, all $q = 0.0379$; Supplementary Figure S4 and Supplementary Table S10).

#### Regional drug effects in PPFM

In PPFM, 5-HT1B-enriched connectivity increased after psilocybin in a left posterior dorsal attention parcel (P47, $\beta = 3.240$, 95% CI 1.805 to 4.675, $q = 0.00834$) and a right visual parcel (P118, $\beta = 3.363$, 95% CI 1.989 to 4.737, $q = 0.00576$; $n = 6$; Supplementary Tables S4 and S5). No other significant regional effects were found in the psilocybin-minus-baseline or methylphenidate-minus-baseline contrasts.

### Supplementary tables

#### Supplementary Table S1. Sample selection and final analysis sample

Counts are reported in the indicated units. For PPFM, one baseline visit was excluded from the 35-visit selection list because its phase-encoding direction differed from the participant's other retained visits.

| Cohort | Stage | Count | Unit | Criterion |
| --- | --- | --- | --- | --- |
| PsiConnect | Initially considered | 65 | participants | Data-completeness screening |
| PsiConnect | Missing psilocybin resting scan | 3 | participants excluded | No paired drug scan |
| PsiConnect | Short psilocybin scan before preprocessing | 1 | participant excluded | 194 volumes, about 176.54 s, below 300 s |
| PsiConnect | Entered preprocessing | 61 | participants | 122 baseline and psilocybin scans |
| PsiConnect | Post-censoring quality exclusions | 4 | participants excluded | Drug scans failed both retained fraction and duration criteria; paired baselines excluded |
| PsiConnect | Final paired sample | 57 | participants | 114 scans |
| PPFM | Initially considered | 7 | participants | Acute-drug and repeated-baseline design |
| PPFM | Participant exclusion | 1 | participant excluded | Both acute psilocybin REST acquisitions retained less than 65% |
| PPFM | Single-REST visit list before final direction exclusion | 35 | visits | 23 baseline, 6 psilocybin, 6 methylphenidate |
| PPFM | Final phase-encoding consistency exclusion | 1 | baseline visit excluded | Only AP REST available; other retained visits for that participant used PA |
| PPFM | Final sample | 6 | participants | 34 selected visits |

#### Supplementary Table S2. Final scans by cohort and condition

Each PsiConnect scan and each selected PPFM visit contributes one resting-state acquisition. Participant counts are repeated across conditions, not summed.

| Cohort | Condition | Participants | Scans or visits |
| --- | --- | --- | --- |
| PsiConnect | Baseline | 57 | 57 |
| PsiConnect | PSIL | 57 | 57 |
| PPFM | Baseline | 6 | 22 |
| PPFM | PSIL | 6 | 6 |
| PPFM | MTP | 6 | 6 |

#### Supplementary Table S3. Quality control and visit selection criteria

Quality-control and visit-selection criteria are summarized below. Model MeanFD and volume-level censoring have separate roles.

| Criterion | Definition |
| --- | --- |
| Volume censoring | FD > 0.30 mm or fMRIPrep non-steady-state flag |
| Retained steady-state volume fraction | At least 0.65 after censoring |
| Retained duration | At least 300 s |
| Residual degrees of freedom | Greater than 20 |
| Nuisance model | Friston-24 motion expansion plus mean white-matter and CSF signals |
| Temporal cleaning | AFNI 3dTproject was used for joint nuisance regression, removal of constant and linear trends, 0.005-Hz high-pass filtering and censoring; only uncensored residual volumes were retained. |
| MeanFD in LME | Scan-level mean displacement in mm, distinct from the individual-volume censor threshold |
| PPFM baseline visit notes | Five visits excluded for fixation interruption (1), drowsiness (2), movement notes (1), or RF flip-angle warning (1) |
| PPFM acquisition choice | One resting-state acquisition was selected per visit, with its run and phase-encoding direction recorded |

#### Supplementary Table S4. Regional drug effects by target and contrast

All 12 target-by-contrast families are shown. Positive and negative counts include regions with BH-FDR-adjusted $q < 0.05$ within each target and contrast. Boundary counts are fits with random-intercept variance below $10^{-10}$. The PPFM contrasts share a fitted model for each target and region.

| Dataset | Target | Contrast | n | Scans | Tests | Positive | Negative | Total | Boundary |
| --- | --- | --- | --- | --- | --- | --- | --- | --- | --- |
| PsiConnect | 5-HT2A | PSIL−BL | 57 | 114 | 216 | 30 | 8 | 38 | 10 |
| PsiConnect | 5-HT1A | PSIL−BL | 57 | 114 | 216 | 53 | 16 | 69 | 3 |
| PsiConnect | 5-HT1B | PSIL−BL | 57 | 114 | 216 | 42 | 5 | 47 | 1 |
| PsiConnect | 5-HTT | PSIL−BL | 57 | 114 | 216 | 72 | 1 | 73 | 1 |
| PPFM | 5-HT2A | PSIL−BL | 6 | 34 | 216 | 0 | 0 | 0 | 13 |
| PPFM | 5-HT2A | MTP−BL | 6 | 34 | 216 | 0 | 0 | 0 | 13 |
| PPFM | 5-HT1A | PSIL−BL | 6 | 34 | 216 | 0 | 0 | 0 | 113 |
| PPFM | 5-HT1A | MTP−BL | 6 | 34 | 216 | 0 | 0 | 0 | 113 |
| PPFM | 5-HT1B | PSIL−BL | 6 | 34 | 216 | 2 | 0 | 2 | 8 |
| PPFM | 5-HT1B | MTP−BL | 6 | 34 | 216 | 0 | 0 | 0 | 8 |
| PPFM | 5-HTT | PSIL−BL | 6 | 34 | 216 | 0 | 0 | 0 | 31 |
| PPFM | 5-HTT | MTP−BL | 6 | 34 | 216 | 0 | 0 | 0 | 31 |

### Supplementary Table S5. Significant regional drug effects after within-target FDR correction

All 229 significant regional effects were observed in the psilocybin-minus-baseline contrast: 227 in PsiConnect and two in PPFM. Both PPFM effects involved 5-HT1B. Beta is the unstandardized model contrast. CI is the two-sided 95% confidence interval. q is the Benjamini–Hochberg-adjusted P value across 216 ROIs within each target and contrast. Cortical labels omit the common 7Networks prefix.

| Cohort | Target | ROI | Atlas label | Beta | SE | 95% CI | t | df | P | q |
|---|---|---|---|---|---|---|---|---|---|---|
| PsiConnect | 5-HT2A | 5 | NAc-rh | 0.6673 | 0.2233 | [0.225, 1.110] | 2.9883 | 110 | 0.00346 | 0.0267 |
| PsiConnect | 5-HT2A | 9 | HIP-lh | 0.9286 | 0.2451 | [0.443, 1.414] | 3.7889 | 110 | < 0.001 | 0.00445 |
| PsiConnect | 5-HT2A | 17 | LH Vis 1 | 1.4515 | 0.3300 | [0.798, 2.106] | 4.3987 | 110 | < 0.001 | 0.00385 |
| PsiConnect | 5-HT2A | 18 | LH Vis 2 | 1.2318 | 0.4424 | [0.355, 2.108] | 2.7845 | 110 | 0.00631 | 0.039 |
| PsiConnect | 5-HT2A | 20 | LH Vis 4 | 2.2928 | 0.5669 | [1.169, 3.416] | 4.0444 | 110 | < 0.001 | 0.00422 |
| PsiConnect | 5-HT2A | 22 | LH Vis 6 | 1.6028 | 0.5081 | [0.596, 2.610] | 3.1547 | 110 | 0.00207 | 0.0179 |
| PsiConnect | 5-HT2A | 25 | LH Vis 9 | 0.7468 | 0.2664 | [0.219, 1.275] | 2.8035 | 110 | 0.00598 | 0.038 |
| PsiConnect | 5-HT2A | 26 | LH Vis 10 | 2.3006 | 0.6502 | [1.012, 3.589] | 3.5385 | 110 | < 0.001 | 0.00672 |
| PsiConnect | 5-HT2A | 27 | LH Vis 11 | 0.9422 | 0.2862 | [0.375, 1.509] | 3.2919 | 110 | 0.00134 | 0.0126 |
| PsiConnect | 5-HT2A | 28 | LH Vis 12 | 1.5045 | 0.4245 | [0.663, 2.346] | 3.5439 | 110 | < 0.001 | 0.00672 |
| PsiConnect | 5-HT2A | 29 | LH Vis 13 | 2.0068 | 0.5140 | [0.988, 3.025] | 3.9047 | 110 | < 0.001 | 0.00428 |
| PsiConnect | 5-HT2A | 30 | LH Vis 14 | 1.2647 | 0.3033 | [0.664, 1.866] | 4.1698 | 110 | < 0.001 | 0.00385 |
| PsiConnect | 5-HT2A | 39 | LH SomMot 9 | 1.3705 | 0.4777 | [0.424, 2.317] | 2.8689 | 110 | 0.00494 | 0.0344 |
| PsiConnect | 5-HT2A | 44 | LH SomMot 14 | 0.6812 | 0.2416 | [0.202, 1.160] | 2.8192 | 110 | 0.00571 | 0.038 |
| PsiConnect | 5-HT2A | 62 | LH SalVentAttn ParOper 3 | −0.9576 | 0.3413 | [−1.634, −0.281] | −2.8063 | 110 | 0.00593 | 0.038 |
| PsiConnect | 5-HT2A | 77 | LH Cont Par 1 | −1.5852 | 0.3707 | [−2.320, −0.851] | −4.2765 | 110 | < 0.001 | 0.00385 |
| PsiConnect | 5-HT2A | 97 | LH Default Par 3 | −1.3703 | 0.3532 | [−2.070, −0.670] | −3.8798 | 110 | < 0.001 | 0.00428 |
| PsiConnect | 5-HT2A | 98 | LH Default Par 4 | −1.7763 | 0.4983 | [−2.764, −0.789] | −3.5650 | 110 | < 0.001 | 0.00672 |
| PsiConnect | 5-HT2A | 112 | LH Default pCunPCC 1 | 1.5162 | 0.5250 | [0.476, 2.557] | 2.8879 | 110 | 0.00467 | 0.0336 |
| PsiConnect | 5-HT2A | 118 | RH Vis 2 | 0.8458 | 0.2212 | [0.407, 1.284] | 3.8243 | 110 | < 0.001 | 0.00428 |
| PsiConnect | 5-HT2A | 119 | RH Vis 3 | 0.9974 | 0.3632 | [0.278, 1.717] | 2.7462 | 110 | 0.00705 | 0.0423 |
| PsiConnect | 5-HT2A | 120 | RH Vis 4 | 1.8949 | 0.4849 | [0.934, 2.856] | 3.9078 | 110 | < 0.001 | 0.00428 |
| PsiConnect | 5-HT2A | 123 | RH Vis 7 | 2.4109 | 0.6087 | [1.205, 3.617] | 3.9607 | 110 | < 0.001 | 0.00428 |
| PsiConnect | 5-HT2A | 125 | RH Vis 9 | 2.1804 | 0.6586 | [0.875, 3.485] | 3.3109 | 110 | 0.00126 | 0.0124 |
| PsiConnect | 5-HT2A | 126 | RH Vis 10 | 2.7121 | 0.6569 | [1.410, 4.014] | 4.1284 | 110 | < 0.001 | 0.00385 |
| PsiConnect | 5-HT2A | 127 | RH Vis 11 | 1.0809 | 0.2824 | [0.521, 1.641] | 3.8269 | 110 | < 0.001 | 0.00428 |
| PsiConnect | 5-HT2A | 128 | RH Vis 12 | 1.2497 | 0.3324 | [0.591, 1.908] | 3.7597 | 110 | < 0.001 | 0.00456 |

| Cohort | Target | ROI | Atlas label | Beta | SE | 95% CI | t | df | P | q |
|---|---|---|---|---|---|---|---|---|---|---|
| PsiConnect | 5-HT2A | 129 | RH Vis 13 | 1.8967 | 0.5267 | [0.853, 2.940] | 3.6012 | 110 | < 0.001 | 0.00672 |
| PsiConnect | 5-HT2A | 130 | RH Vis 14 | 1.8434 | 0.5149 | [0.823, 2.864] | 3.5802 | 110 | < 0.001 | 0.00672 |
| PsiConnect | 5-HT2A | 140 | RH SomMot 9 | 1.0146 | 0.3331 | [0.355, 1.675] | 3.0461 | 110 | 0.0029 | 0.0241 |
| PsiConnect | 5-HT2A | 143 | RH SomMot 12 | 1.4058 | 0.5225 | [0.370, 2.441] | 2.6904 | 110 | 0.00825 | 0.0477 |
| PsiConnect | 5-HT2A | 144 | RH SomMot 13 | 1.3954 | 0.4660 | [0.472, 2.319] | 2.9945 | 110 | 0.0034 | 0.0267 |
| PsiConnect | 5-HT2A | 155 | RH DorsAttn Post 5 | 0.9067 | 0.3128 | [0.287, 1.527] | 2.8989 | 110 | 0.00452 | 0.0336 |
| PsiConnect | 5-HT2A | 181 | RH Cont Par 1 | −0.9405 | 0.2671 | [−1.470, −0.411] | −3.5208 | 110 | < 0.001 | 0.00677 |
| PsiConnect | 5-HT2A | 182 | RH Cont Par 2 | −1.0651 | 0.2988 | [−1.657, −0.473] | −3.5647 | 110 | < 0.001 | 0.00672 |
| PsiConnect | 5-HT2A | 199 | RH Default Par 2 | −0.9874 | 0.2928 | [−1.568, −0.407] | −3.3719 | 110 | 0.00103 | 0.0106 |
| PsiConnect | 5-HT2A | 200 | RH Default Par 3 | −1.3759 | 0.4313 | [−2.231, −0.521] | −3.1900 | 110 | 0.00185 | 0.0167 |
| PsiConnect | 5-HT2A | 214 | RH Default pCunPCC 1 | 1.3860 | 0.5163 | [0.363, 2.409] | 2.6846 | 110 | 0.00839 | 0.0477 |
| PsiConnect | 5-HT1A | 5 | NAc-rh | −0.6267 | 0.2268 | [−1.076, −0.177] | −2.7626 | 110 | 0.00672 | 0.0285 |
| PsiConnect | 5-HT1A | 6 | GP-rh | −0.3919 | 0.1469 | [−0.683, −0.101] | −2.6670 | 110 | 0.00881 | 0.0312 |
| PsiConnect | 5-HT1A | 13 | NAc-lh | −0.8754 | 0.2763 | [−1.423, −0.328] | −3.1684 | 110 | 0.00199 | 0.0119 |
| PsiConnect | 5-HT1A | 14 | GP-lh | −0.5317 | 0.2051 | [−0.938, −0.125] | −2.5919 | 110 | 0.0108 | 0.0353 |
| PsiConnect | 5-HT1A | 17 | LH Vis 1 | 1.6054 | 0.4197 | [0.774, 2.437] | 3.8255 | 110 | < 0.001 | 0.00276 |
| PsiConnect | 5-HT1A | 18 | LH Vis 2 | 2.1938 | 0.6449 | [0.916, 3.472] | 3.4015 | 110 | < 0.001 | 0.00748 |
| PsiConnect | 5-HT1A | 20 | LH Vis 4 | 3.5499 | 0.8439 | [1.878, 5.222] | 4.2068 | 110 | < 0.001 | 0.00164 |
| PsiConnect | 5-HT1A | 21 | LH Vis 5 | 1.1281 | 0.4217 | [0.292, 1.964] | 2.6752 | 110 | 0.00861 | 0.0312 |
| PsiConnect | 5-HT1A | 22 | LH Vis 6 | 2.5775 | 0.5816 | [1.425, 3.730] | 4.4318 | 110 | < 0.001 | 0.00164 |
| PsiConnect | 5-HT1A | 23 | LH Vis 7 | 2.7357 | 0.6660 | [1.416, 4.055] | 4.1079 | 110 | < 0.001 | 0.00185 |
| PsiConnect | 5-HT1A | 25 | LH Vis 9 | 1.2246 | 0.4536 | [0.326, 2.124] | 2.6996 | 110 | 0.00804 | 0.0312 |
| PsiConnect | 5-HT1A | 26 | LH Vis 10 | 3.6332 | 0.9154 | [1.819, 5.447] | 3.9690 | 110 | < 0.001 | 0.00207 |
| PsiConnect | 5-HT1A | 27 | LH Vis 11 | 1.3843 | 0.4234 | [0.545, 2.223] | 3.2695 | 110 | 0.00144 | 0.00942 |
| PsiConnect | 5-HT1A | 28 | LH Vis 12 | 2.0876 | 0.5591 | [0.980, 3.196] | 3.7338 | 110 | < 0.001 | 0.00309 |
| PsiConnect | 5-HT1A | 29 | LH Vis 13 | 2.9648 | 0.7027 | [1.572, 4.357] | 4.2192 | 110 | < 0.001 | 0.00164 |
| PsiConnect | 5-HT1A | 30 | LH Vis 14 | 1.9773 | 0.4898 | [1.007, 2.948] | 4.0373 | 110 | < 0.001 | 0.00197 |
| PsiConnect | 5-HT1A | 39 | LH SomMot 9 | 1.4355 | 0.4991 | [0.446, 2.425] | 2.8761 | 110 | 0.00484 | 0.0227 |
| PsiConnect | 5-HT1A | 40 | LH SomMot 10 | 1.3293 | 0.4960 | [0.346, 2.312] | 2.6799 | 110 | 0.0085 | 0.0312 |
| PsiConnect | 5-HT1A | 41 | LH SomMot 11 | 1.1487 | 0.3801 | [0.395, 1.902] | 3.0220 | 110 | 0.00312 | 0.0165 |
| PsiConnect | 5-HT1A | 42 | LH SomMot 12 | 1.1823 | 0.4431 | [0.304, 2.060] | 2.6683 | 110 | 0.00878 | 0.0312 |

| Cohort | Target | ROI | Atlas label | Beta | SE | 95% CI | t | df | P | q |
|---|---|---|---|---|---|---|---|---|---|---|
| PsiConnect | 5-HT1A | 43 | LH SomMot 13 | 1.5927 | 0.5142 | [0.574, 2.612] | 3.0974 | 110 | 0.00248 | 0.0145 |
| PsiConnect | 5-HT1A | 44 | LH SomMot 14 | 0.7445 | 0.2813 | [0.187, 1.302] | 2.6464 | 110 | 0.00933 | 0.0325 |
| PsiConnect | 5-HT1A | 45 | LH SomMot 15 | 1.1674 | 0.4096 | [0.356, 1.979] | 2.8498 | 110 | 0.00522 | 0.024 |
| PsiConnect | 5-HT1A | 49 | LH DorsAttn Post 3 | 1.3701 | 0.3114 | [0.753, 1.987] | 4.4004 | 110 | < 0.001 | 0.00164 |
| PsiConnect | 5-HT1A | 51 | LH DorsAttn Post 5 | 1.1428 | 0.3806 | [0.389, 1.897] | 3.0027 | 110 | 0.00331 | 0.017 |
| PsiConnect | 5-HT1A | 53 | LH DorsAttn Post 7 | 2.1176 | 0.4808 | [1.165, 3.070] | 4.4045 | 110 | < 0.001 | 0.00164 |
| PsiConnect | 5-HT1A | 54 | LH DorsAttn Post 8 | 1.5778 | 0.4695 | [0.647, 2.508] | 3.3607 | 110 | 0.00107 | 0.00775 |
| PsiConnect | 5-HT1A | 56 | LH DorsAttn Post 10 | 1.1468 | 0.3727 | [0.408, 1.886] | 3.0768 | 110 | 0.00264 | 0.015 |
| PsiConnect | 5-HT1A | 57 | LH DorsAttn FEF 1 | 0.6695 | 0.2395 | [0.195, 1.144] | 2.7956 | 110 | 0.00611 | 0.027 |
| PsiConnect | 5-HT1A | 58 | LH DorsAttn FEF 2 | 0.5998 | 0.2317 | [0.141, 1.059] | 2.5888 | 110 | 0.0109 | 0.0353 |
| PsiConnect | 5-HT1A | 62 | LH SalVentAttn ParOper 3 | −1.0638 | 0.3784 | [−1.814, −0.314] | −2.8112 | 110 | 0.00584 | 0.0263 |
| PsiConnect | 5-HT1A | 63 | LH SalVentAttn FrOperIns 1 | −0.8486 | 0.3054 | [−1.454, −0.243] | −2.7788 | 110 | 0.00642 | 0.0277 |
| PsiConnect | 5-HT1A | 78 | LH Cont Par 2 | 0.8686 | 0.3254 | [0.224, 1.513] | 2.6698 | 110 | 0.00874 | 0.0312 |
| PsiConnect | 5-HT1A | 96 | LH Default Par 2 | 1.0583 | 0.3164 | [0.431, 1.685] | 3.3449 | 110 | 0.00113 | 0.00785 |
| PsiConnect | 5-HT1A | 97 | LH Default Par 3 | −0.7476 | 0.2797 | [−1.302, −0.193] | −2.6729 | 110 | 0.00867 | 0.0312 |
| PsiConnect | 5-HT1A | 112 | LH Default pCunPCC 1 | 1.9016 | 0.5322 | [0.847, 2.956] | 3.5732 | 110 | < 0.001 | 0.00493 |
| PsiConnect | 5-HT1A | 118 | RH Vis 2 | 0.7370 | 0.2557 | [0.230, 1.244] | 2.8823 | 110 | 0.00475 | 0.0227 |
| PsiConnect | 5-HT1A | 119 | RH Vis 3 | 1.9299 | 0.5720 | [0.796, 3.063] | 3.3742 | 110 | 0.00102 | 0.00775 |
| PsiConnect | 5-HT1A | 120 | RH Vis 4 | 3.0310 | 0.7593 | [1.526, 4.536] | 3.9917 | 110 | < 0.001 | 0.00207 |
| PsiConnect | 5-HT1A | 121 | RH Vis 5 | 1.2788 | 0.5113 | [0.266, 2.292] | 2.5011 | 110 | 0.0139 | 0.044 |
| PsiConnect | 5-HT1A | 122 | RH Vis 6 | 2.4687 | 0.6728 | [1.135, 3.802] | 3.6693 | 110 | < 0.001 | 0.0037 |
| PsiConnect | 5-HT1A | 123 | RH Vis 7 | 3.5171 | 0.8886 | [1.756, 5.278] | 3.9579 | 110 | < 0.001 | 0.00207 |
| PsiConnect | 5-HT1A | 125 | RH Vis 9 | 4.1496 | 1.0018 | [2.164, 6.135] | 4.1421 | 110 | < 0.001 | 0.00183 |
| PsiConnect | 5-HT1A | 126 | RH Vis 10 | 3.4624 | 0.9156 | [1.648, 5.277] | 3.7817 | 110 | < 0.001 | 0.00304 |
| PsiConnect | 5-HT1A | 127 | RH Vis 11 | 1.3244 | 0.3749 | [0.581, 2.067] | 3.5327 | 110 | < 0.001 | 0.00521 |
| PsiConnect | 5-HT1A | 128 | RH Vis 12 | 2.0423 | 0.5285 | [0.995, 3.090] | 3.8643 | 110 | < 0.001 | 0.00255 |
| PsiConnect | 5-HT1A | 129 | RH Vis 13 | 2.8410 | 0.7296 | [1.395, 4.287] | 3.8940 | 110 | < 0.001 | 0.00244 |
| PsiConnect | 5-HT1A | 130 | RH Vis 14 | 3.1293 | 0.7355 | [1.672, 4.587] | 4.2544 | 110 | < 0.001 | 0.00164 |
| PsiConnect | 5-HT1A | 131 | RH Vis 15 | 1.3911 | 0.3716 | [0.655, 2.128] | 3.7434 | 110 | < 0.001 | 0.00309 |
| PsiConnect | 5-HT1A | 143 | RH SomMot 12 | 1.6913 | 0.5526 | [0.596, 2.786] | 3.0608 | 110 | 0.00277 | 0.0154 |
| PsiConnect | 5-HT1A | 144 | RH SomMot 13 | 1.3806 | 0.4557 | [0.478, 2.284] | 3.0300 | 110 | 0.00305 | 0.0165 |

| Cohort | Target | ROI | Atlas label | Beta | SE | 95% CI | t | df | P | q |
| --- | --- | --- | --- | --- | --- | --- | --- | --- | --- | --- |
| PsiConnect | 5-HT1A | 146 | RH SomMot 15 | 0.7792 | 0.2951 | [0.194, 1.364] | 2.6406 | 110 | 0.00948 | 0.0325 |
| PsiConnect | 5-HT1A | 148 | RH SomMot 17 | 1.2810 | 0.4707 | [0.348, 2.214] | 2.7214 | 110 | 0.00756 | 0.0308 |
| PsiConnect | 5-HT1A | 149 | RH SomMot 18 | 1.5922 | 0.4953 | [0.611, 2.574] | 3.2145 | 110 | 0.00172 | 0.0106 |
| PsiConnect | 5-HT1A | 155 | RH DorsAttn Post 5 | 0.9279 | 0.3371 | [0.260, 1.596] | 2.7521 | 110 | 0.00693 | 0.0288 |
| PsiConnect | 5-HT1A | 156 | RH DorsAttn Post 6 | 1.5538 | 0.4679 | [0.627, 2.481] | 3.3209 | 110 | 0.00122 | 0.00822 |
| PsiConnect | 5-HT1A | 158 | RH DorsAttn Post 8 | 1.2179 | 0.3435 | [0.537, 1.899] | 3.5459 | 110 | < 0.001 | 0.00518 |
| PsiConnect | 5-HT1A | 160 | RH DorsAttn Post 10 | 1.0166 | 0.3771 | [0.269, 1.764] | 2.6960 | 110 | 0.00812 | 0.0312 |
| PsiConnect | 5-HT1A | 181 | RH Cont Par 1 | −1.3268 | 0.3114 | [−1.944, −0.710] | −4.2601 | 110 | < 0.001 | 0.00164 |
| PsiConnect | 5-HT1A | 183 | RH Cont Par 3 | 0.9632 | 0.2868 | [0.395, 1.532] | 3.3587 | 110 | 0.00108 | 0.00775 |
| PsiConnect | 5-HT1A | 190 | RH Cont PFCl 5 | −0.5504 | 0.1903 | [−0.928, −0.173] | −2.8919 | 110 | 0.00462 | 0.0227 |
| PsiConnect | 5-HT1A | 194 | RH Cont Cing 1 | −1.3360 | 0.3576 | [−2.045, −0.627] | −3.7357 | 110 | < 0.001 | 0.00309 |
| PsiConnect | 5-HT1A | 196 | RH Cont PFCmp 1 | −0.7173 | 0.2741 | [−1.261, −0.174] | −2.6170 | 110 | 0.0101 | 0.0342 |
| PsiConnect | 5-HT1A | 199 | RH Default Par 2 | −0.9845 | 0.2423 | [−1.465, −0.504] | −4.0640 | 110 | < 0.001 | 0.00196 |
| PsiConnect | 5-HT1A | 206 | RH Default PFCv 1 | −0.7055 | 0.2057 | [−1.113, −0.298] | −3.4293 | 110 | < 0.001 | 0.00708 |
| PsiConnect | 5-HT1A | 208 | RH Default PFCdPFCm 2 | −0.8275 | 0.2783 | [−1.379, −0.276] | −2.9728 | 110 | 0.00363 | 0.0182 |
| PsiConnect | 5-HT1A | 209 | RH Default PFCdPFCm 3 | −0.5240 | 0.2025 | [−0.925, −0.123] | −2.5880 | 110 | 0.011 | 0.0353 |
| PsiConnect | 5-HT1A | 211 | RH Default PFCdPFCm 5 | −0.6116 | 0.2468 | [−1.101, −0.122] | −2.4776 | 110 | 0.0147 | 0.0462 |
| PsiConnect | 5-HT1A | 214 | RH Default pCunPCC 1 | 1.6577 | 0.5140 | [0.639, 2.676] | 3.2251 | 110 | 0.00166 | 0.0105 |
| PsiConnect | 5-HT1B | 1 | HIP-rh | 0.8167 | 0.2033 | [0.414, 1.220] | 4.0167 | 110 | < 0.001 | 0.0018 |
| PsiConnect | 5-HT1B | 3 | pTHA-rh | 1.0000 | 0.2096 | [0.585, 1.415] | 4.7703 | 110 | < 0.001 | < 0.001 |
| PsiConnect | 5-HT1B | 5 | NAc-rh | 0.9948 | 0.1925 | [0.613, 1.376] | 5.1686 | 110 | < 0.001 | < 0.001 |
| PsiConnect | 5-HT1B | 8 | CAU-rh | 0.6965 | 0.2311 | [0.238, 1.155] | 3.0135 | 110 | 0.00321 | 0.021 |
| PsiConnect | 5-HT1B | 9 | HIP-lh | 1.0416 | 0.2271 | [0.591, 1.492] | 4.5857 | 110 | < 0.001 | < 0.001 |
| PsiConnect | 5-HT1B | 11 | pTHA-lh | 0.5686 | 0.1725 | [0.227, 0.910] | 3.2966 | 110 | 0.00132 | 0.0105 |
| PsiConnect | 5-HT1B | 13 | NAc-lh | 1.1791 | 0.2471 | [0.689, 1.669] | 4.7719 | 110 | < 0.001 | < 0.001 |
| PsiConnect | 5-HT1B | 17 | LH Vis 1 | 1.4420 | 0.2809 | [0.885, 1.999] | 5.1342 | 110 | < 0.001 | < 0.001 |
| PsiConnect | 5-HT1B | 19 | LH Vis 3 | 0.8642 | 0.2733 | [0.323, 1.406] | 3.1619 | 110 | 0.00203 | 0.0146 |
| PsiConnect | 5-HT1B | 22 | LH Vis 6 | 1.1747 | 0.4103 | [0.362, 1.988] | 2.8634 | 110 | 0.00502 | 0.0305 |
| PsiConnect | 5-HT1B | 27 | LH Vis 11 | 0.6280 | 0.2252 | [0.182, 1.074] | 2.7891 | 110 | 0.00623 | 0.0354 |
| PsiConnect | 5-HT1B | 28 | LH Vis 12 | 1.1963 | 0.3019 | [0.598, 1.795] | 3.9627 | 110 | < 0.001 | 0.00202 |
| PsiConnect | 5-HT1B | 33 | LH SomMot 3 | 0.8406 | 0.3229 | [0.201, 1.480] | 2.6037 | 110 | 0.0105 | 0.0493 |

| Cohort | Target | ROI | Atlas label | Beta | SE | 95% CI | t | df | P | q |
|---|---|---|---|---|---|---|---|---|---|---|
| PsiConnect | 5-HT1B | 35 | LH SomMot 5 | 1.1046 | 0.4064 | [0.299, 1.910] | 2.7180 | 110 | 0.00763 | 0.0412 |
| PsiConnect | 5-HT1B | 47 | LH DorsAttn Post 1 | 0.5577 | 0.1847 | [0.192, 0.924] | 3.0201 | 110 | 0.00314 | 0.021 |
| PsiConnect | 5-HT1B | 62 | LH SalVentAttn ParOper 3 | −1.0389 | 0.3426 | [−1.718, −0.360] | −3.0323 | 110 | 0.00303 | 0.021 |
| PsiConnect | 5-HT1B | 77 | LH Cont Par 1 | −1.3053 | 0.3410 | [−1.981, −0.630] | −3.8280 | 110 | < 0.001 | 0.00273 |
| PsiConnect | 5-HT1B | 87 | LH Cont pCun 1 | 1.2855 | 0.4498 | [0.394, 2.177] | 2.8582 | 110 | 0.0051 | 0.0305 |
| PsiConnect | 5-HT1B | 92 | LH Default Temp 3 | 0.8296 | 0.3050 | [0.225, 1.434] | 2.7198 | 110 | 0.00759 | 0.0412 |
| PsiConnect | 5-HT1B | 96 | LH Default Par 2 | 1.4076 | 0.3567 | [0.701, 2.114] | 3.9466 | 110 | < 0.001 | 0.00202 |
| PsiConnect | 5-HT1B | 100 | LH Default PFC 2 | 1.5567 | 0.3030 | [0.956, 2.157] | 5.1374 | 110 | < 0.001 | < 0.001 |
| PsiConnect | 5-HT1B | 104 | LH Default PFC 6 | 0.6809 | 0.2552 | [0.175, 1.187] | 2.6678 | 110 | 0.00879 | 0.0431 |
| PsiConnect | 5-HT1B | 112 | LH Default pCunPCC 1 | 2.9396 | 0.4813 | [1.986, 3.893] | 6.1076 | 110 | < 0.001 | < 0.001 |
| PsiConnect | 5-HT1B | 113 | LH Default pCunPCC 2 | 1.1057 | 0.4268 | [0.260, 1.951] | 2.5909 | 110 | 0.0109 | 0.049954 |
| PsiConnect | 5-HT1B | 116 | LH Default PHC 1 | 1.2843 | 0.2327 | [0.823, 1.745] | 5.5204 | 110 | < 0.001 | < 0.001 |
| PsiConnect | 5-HT1B | 117 | RH Vis 1 | 0.6337 | 0.1678 | [0.301, 0.966] | 3.7759 | 110 | < 0.001 | 0.00284 |
| PsiConnect | 5-HT1B | 118 | RH Vis 2 | 1.5896 | 0.2187 | [1.156, 2.023] | 7.2690 | 110 | < 0.001 | < 0.001 |
| PsiConnect | 5-HT1B | 123 | RH Vis 7 | 1.8891 | 0.4838 | [0.930, 2.848] | 3.9051 | 110 | < 0.001 | 0.0022 |
| PsiConnect | 5-HT1B | 126 | RH Vis 10 | 1.7769 | 0.4711 | [0.843, 2.710] | 3.7720 | 110 | < 0.001 | 0.00284 |
| PsiConnect | 5-HT1B | 127 | RH Vis 11 | 0.6957 | 0.2414 | [0.217, 1.174] | 2.8814 | 110 | 0.00476 | 0.0302 |
| PsiConnect | 5-HT1B | 129 | RH Vis 13 | 1.3652 | 0.3911 | [0.590, 2.140] | 3.4904 | 110 | < 0.001 | 0.00653 |
| PsiConnect | 5-HT1B | 130 | RH Vis 14 | 1.1012 | 0.4124 | [0.284, 1.918] | 2.6704 | 110 | 0.00873 | 0.0431 |
| PsiConnect | 5-HT1B | 134 | RH SomMot 3 | 0.8563 | 0.3005 | [0.261, 1.452] | 2.8494 | 110 | 0.00523 | 0.0305 |
| PsiConnect | 5-HT1B | 137 | RH SomMot 6 | 0.9723 | 0.3677 | [0.244, 1.701] | 2.6440 | 110 | 0.00939 | 0.0451 |
| PsiConnect | 5-HT1B | 140 | RH SomMot 9 | 0.9946 | 0.2980 | [0.404, 1.585] | 3.3377 | 110 | 0.00115 | 0.00958 |
| PsiConnect | 5-HT1B | 144 | RH SomMot 13 | 1.1576 | 0.3625 | [0.439, 1.876] | 3.1936 | 110 | 0.00183 | 0.0137 |
| PsiConnect | 5-HT1B | 152 | RH DorsAttn Post 2 | 0.8008 | 0.2121 | [0.380, 1.221] | 3.7754 | 110 | < 0.001 | 0.00284 |
| PsiConnect | 5-HT1B | 159 | RH DorsAttn Post 9 | 0.9704 | 0.3029 | [0.370, 1.571] | 3.2035 | 110 | 0.00178 | 0.0137 |
| PsiConnect | 5-HT1B | 181 | RH Cont Par 1 | −1.0138 | 0.2720 | [−1.553, −0.475] | −3.7276 | 110 | < 0.001 | 0.00316 |
| PsiConnect | 5-HT1B | 182 | RH Cont Par 2 | −1.3691 | 0.3150 | [−1.993, −0.745] | −4.3468 | 110 | < 0.001 | < 0.001 |
| PsiConnect | 5-HT1B | 188 | RH Cont PFCl 3 | −0.6411 | 0.2391 | [−1.115, −0.167] | −2.6813 | 110 | 0.00846 | 0.0431 |
| PsiConnect | 5-HT1B | 193 | RH Cont pCun 1 | 1.6338 | 0.4730 | [0.696, 2.571] | 3.4541 | 110 | < 0.001 | 0.00707 |
| PsiConnect | 5-HT1B | 198 | RH Default Par 1 | 1.2416 | 0.3381 | [0.572, 1.912] | 3.6723 | 110 | < 0.001 | 0.00366 |
| PsiConnect | 5-HT1B | 207 | RH Default PFCdPFCm 1 | 1.1682 | 0.2323 | [0.708, 1.629] | 5.0288 | 110 | < 0.001 | < 0.001 |

| Cohort | Target | ROI | Atlas label | Beta | SE | 95% CI | t | df | P | q |
|---|---|---|---|---|---|---|---|---|---|---|
| PsiConnect | 5-HT1B | 208 | RH Default PFCdPFCm 2 | 0.9358 | 0.2746 | [0.392, 1.480] | 3.4075 | 110 | < 0.001 | 0.00792 |
| PsiConnect | 5-HT1B | 214 | RH Default pCunPCC 1 | 3.1134 | 0.5521 | [2.019, 4.207] | 5.6392 | 110 | < 0.001 | < 0.001 |
| PsiConnect | 5-HT1B | 215 | RH Default pCunPCC 2 | 1.2850 | 0.4746 | [0.344, 2.226] | 2.7072 | 110 | 0.00787 | 0.0414 |
| PsiConnect | 5-HTT | 8 | CAU-rh | −0.7965 | 0.2930 | [−1.377, −0.216] | −2.7180 | 110 | 0.00763 | 0.0279 |
| PsiConnect | 5-HTT | 11 | pTHA-lh | 0.6101 | 0.2245 | [0.165, 1.055] | 2.7176 | 110 | 0.00764 | 0.0279 |
| PsiConnect | 5-HTT | 17 | LH Vis 1 | 1.4207 | 0.4918 | [0.446, 2.395] | 2.8886 | 110 | 0.00466 | 0.0191 |
| PsiConnect | 5-HTT | 18 | LH Vis 2 | 2.2894 | 0.7622 | [0.779, 3.800] | 3.0035 | 110 | 0.0033 | 0.0167 |
| PsiConnect | 5-HTT | 19 | LH Vis 3 | 1.7660 | 0.5183 | [0.739, 2.793] | 3.4074 | 110 | < 0.001 | 0.00734 |
| PsiConnect | 5-HTT | 20 | LH Vis 4 | 2.8297 | 0.8649 | [1.116, 4.544] | 3.2716 | 110 | 0.00143 | 0.00935 |
| PsiConnect | 5-HTT | 21 | LH Vis 5 | 1.5443 | 0.5765 | [0.402, 2.687] | 2.6787 | 110 | 0.00852 | 0.0291 |
| PsiConnect | 5-HTT | 22 | LH Vis 6 | 2.2980 | 0.7165 | [0.878, 3.718] | 3.2074 | 110 | 0.00175 | 0.0108 |
| PsiConnect | 5-HTT | 23 | LH Vis 7 | 2.0127 | 0.5998 | [0.824, 3.201] | 3.3555 | 110 | 0.00109 | 0.00758 |
| PsiConnect | 5-HTT | 24 | LH Vis 8 | 1.5229 | 0.5127 | [0.507, 2.539] | 2.9702 | 110 | 0.00366 | 0.017 |
| PsiConnect | 5-HTT | 26 | LH Vis 10 | 2.9068 | 0.8215 | [1.279, 4.535] | 3.5384 | 110 | < 0.001 | 0.0058 |
| PsiConnect | 5-HTT | 27 | LH Vis 11 | 1.5789 | 0.5059 | [0.576, 2.581] | 3.1211 | 110 | 0.0023 | 0.0131 |
| PsiConnect | 5-HTT | 28 | LH Vis 12 | 2.0243 | 0.5998 | [0.836, 3.213] | 3.3749 | 110 | 0.00102 | 0.00758 |
| PsiConnect | 5-HTT | 29 | LH Vis 13 | 2.3552 | 0.6864 | [0.995, 3.716] | 3.4310 | 110 | < 0.001 | 0.00733 |
| PsiConnect | 5-HTT | 30 | LH Vis 14 | 1.6520 | 0.5242 | [0.613, 2.691] | 3.1517 | 110 | 0.00209 | 0.0126 |
| PsiConnect | 5-HTT | 36 | LH SomMot 6 | 1.9112 | 0.6396 | [0.644, 3.179] | 2.9882 | 110 | 0.00346 | 0.0167 |
| PsiConnect | 5-HTT | 41 | LH SomMot 11 | 1.3616 | 0.4728 | [0.425, 2.299] | 2.8797 | 110 | 0.00479 | 0.0191 |
| PsiConnect | 5-HTT | 43 | LH SomMot 13 | 1.7655 | 0.7130 | [0.352, 3.178] | 2.4761 | 110 | 0.0148 | 0.0444 |
| PsiConnect | 5-HTT | 47 | LH DorsAttn Post 1 | 0.9515 | 0.3483 | [0.261, 1.642] | 2.7317 | 110 | 0.00734 | 0.0278 |
| PsiConnect | 5-HTT | 48 | LH DorsAttn Post 2 | 1.1869 | 0.3113 | [0.570, 1.804] | 3.8130 | 110 | < 0.001 | 0.00327 |
| PsiConnect | 5-HTT | 49 | LH DorsAttn Post 3 | 1.6732 | 0.3462 | [0.987, 2.359] | 4.8330 | 110 | < 0.001 | < 0.001 |
| PsiConnect | 5-HTT | 52 | LH DorsAttn Post 6 | 1.3558 | 0.3705 | [0.622, 2.090] | 3.6598 | 110 | < 0.001 | 0.00443 |
| PsiConnect | 5-HTT | 53 | LH DorsAttn Post 7 | 2.4362 | 0.5208 | [1.404, 3.468] | 4.6774 | 110 | < 0.001 | < 0.001 |
| PsiConnect | 5-HTT | 54 | LH DorsAttn Post 8 | 1.7478 | 0.5123 | [0.732, 2.763] | 3.4115 | 110 | < 0.001 | 0.00734 |
| PsiConnect | 5-HTT | 55 | LH DorsAttn Post 9 | 1.4468 | 0.3184 | [0.816, 2.078] | 4.5446 | 110 | < 0.001 | < 0.001 |
| PsiConnect | 5-HTT | 56 | LH DorsAttn Post 10 | 1.1578 | 0.4274 | [0.311, 2.005] | 2.7086 | 110 | 0.00784 | 0.0279 |
| PsiConnect | 5-HTT | 69 | LH SalVentAttn Med 2 | 0.6586 | 0.2600 | [0.143, 1.174] | 2.5333 | 110 | 0.0127 | 0.0387 |
| PsiConnect | 5-HTT | 77 | LH Cont Par 1 | 1.4892 | 0.3146 | [0.866, 2.113] | 4.7332 | 110 | < 0.001 | < 0.001 |

| Cohort | Target | ROI | Atlas label | Beta | SE | 95% CI | t | df | P | q |
|---|---|---|---|---|---|---|---|---|---|---|
| PsiConnect | 5-HTT | 78 | LH Cont Par 2 | 1.5904 | 0.3981 | [0.802, 2.379] | 3.9955 | 110 | < 0.001 | 0.00303 |
| PsiConnect | 5-HTT | 79 | LH Cont Par 3 | 1.1378 | 0.3434 | [0.457, 1.818] | 3.3135 | 110 | 0.00125 | 0.00842 |
| PsiConnect | 5-HTT | 80 | LH Cont Temp 1 | 0.9627 | 0.2440 | [0.479, 1.446] | 3.9459 | 110 | < 0.001 | 0.00303 |
| PsiConnect | 5-HTT | 82 | LH Cont PFCl 1 | 0.9649 | 0.3345 | [0.302, 1.628] | 2.8847 | 110 | 0.00471 | 0.0191 |
| PsiConnect | 5-HTT | 83 | LH Cont PFCl 2 | 0.7097 | 0.2697 | [0.175, 1.244] | 2.6316 | 110 | 0.00972 | 0.0318 |
| PsiConnect | 5-HTT | 84 | LH Cont PFCl 3 | 0.8752 | 0.2442 | [0.391, 1.359] | 3.5840 | 110 | < 0.001 | 0.0052 |
| PsiConnect | 5-HTT | 85 | LH Cont PFCl 4 | 1.3110 | 0.3301 | [0.657, 1.965] | 3.9717 | 110 | < 0.001 | 0.00303 |
| PsiConnect | 5-HTT | 86 | LH Cont PFCl 5 | 1.2454 | 0.3264 | [0.599, 1.892] | 3.8157 | 110 | < 0.001 | 0.00327 |
| PsiConnect | 5-HTT | 87 | LH Cont pCun 1 | 1.5196 | 0.4149 | [0.697, 2.342] | 3.6626 | 110 | < 0.001 | 0.00443 |
| PsiConnect | 5-HTT | 95 | LH Default Par 1 | 1.1094 | 0.4326 | [0.252, 1.967] | 2.5643 | 110 | 0.0117 | 0.0371 |
| PsiConnect | 5-HTT | 96 | LH Default Par 2 | 1.5658 | 0.3385 | [0.895, 2.237] | 4.6261 | 110 | < 0.001 | < 0.001 |
| PsiConnect | 5-HTT | 97 | LH Default Par 3 | 1.0354 | 0.2976 | [0.446, 1.625] | 3.4791 | 110 | < 0.001 | 0.00678 |
| PsiConnect | 5-HTT | 98 | LH Default Par 4 | 1.3403 | 0.3973 | [0.553, 2.128] | 3.3738 | 110 | 0.00102 | 0.00758 |
| PsiConnect | 5-HTT | 101 | LH Default PFC 3 | 1.1086 | 0.4322 | [0.252, 1.965] | 2.5652 | 110 | 0.0117 | 0.0371 |
| PsiConnect | 5-HTT | 102 | LH Default PFC 4 | 0.5200 | 0.1967 | [0.130, 0.910] | 2.6432 | 110 | 0.00941 | 0.0313 |
| PsiConnect | 5-HTT | 103 | LH Default PFC 5 | 0.9573 | 0.3779 | [0.208, 1.706] | 2.5331 | 110 | 0.0127 | 0.0387 |
| PsiConnect | 5-HTT | 109 | LH Default PFC 11 | 0.9717 | 0.3252 | [0.327, 1.616] | 2.9875 | 110 | 0.00347 | 0.0167 |
| PsiConnect | 5-HTT | 110 | LH Default PFC 12 | 0.6574 | 0.2676 | [0.127, 1.188] | 2.4562 | 110 | 0.0156 | 0.0462 |
| PsiConnect | 5-HTT | 112 | LH Default pCunPCC 1 | 1.5707 | 0.5191 | [0.542, 2.599] | 3.0261 | 110 | 0.00308 | 0.0167 |
| PsiConnect | 5-HTT | 115 | LH Default pCunPCC 4 | 1.0399 | 0.3404 | [0.365, 1.715] | 3.0545 | 110 | 0.00283 | 0.0157 |
| PsiConnect | 5-HTT | 119 | RH Vis 3 | 2.3493 | 0.6983 | [0.965, 3.733] | 3.3643 | 110 | 0.00106 | 0.00758 |
| PsiConnect | 5-HTT | 120 | RH Vis 4 | 2.3250 | 0.7726 | [0.794, 3.856] | 3.0092 | 110 | 0.00325 | 0.0167 |
| PsiConnect | 5-HTT | 121 | RH Vis 5 | 1.9020 | 0.6520 | [0.610, 3.194] | 2.9173 | 110 | 0.00428 | 0.0185 |
| PsiConnect | 5-HTT | 122 | RH Vis 6 | 2.7908 | 0.7579 | [1.289, 4.293] | 3.6823 | 110 | < 0.001 | 0.00443 |
| PsiConnect | 5-HTT | 123 | RH Vis 7 | 2.7889 | 0.9549 | [0.896, 4.681] | 2.9206 | 110 | 0.00424 | 0.0185 |
| PsiConnect | 5-HTT | 124 | RH Vis 8 | 1.7337 | 0.5788 | [0.587, 2.881] | 2.9954 | 110 | 0.00339 | 0.0167 |
| PsiConnect | 5-HTT | 125 | RH Vis 9 | 3.3183 | 0.9142 | [1.507, 5.130] | 3.6299 | 110 | < 0.001 | 0.00466 |
| PsiConnect | 5-HTT | 126 | RH Vis 10 | 2.5142 | 0.8482 | [0.833, 4.195] | 2.9642 | 110 | 0.00372 | 0.017 |
| PsiConnect | 5-HTT | 127 | RH Vis 11 | 1.1420 | 0.3999 | [0.349, 1.935] | 2.8556 | 110 | 0.00514 | 0.0202 |
| PsiConnect | 5-HTT | 128 | RH Vis 12 | 1.6510 | 0.5716 | [0.518, 2.784] | 2.8885 | 110 | 0.00466 | 0.0191 |
| PsiConnect | 5-HTT | 129 | RH Vis 13 | 2.3647 | 0.7371 | [0.904, 3.825] | 3.2083 | 110 | 0.00175 | 0.0108 |

| Cohort | Target | ROI | Atlas label | Beta | SE | 95% CI | t | df | P | q |
|---|---|---|---|---|---|---|---|---|---|---|
| PsiConnect | 5-HTT | 130 | RH Vis 14 | 2.7928 | 0.7528 | [1.301, 4.285] | 3.7099 | 110 | < 0.001 | 0.00441 |
| PsiConnect | 5-HTT | 131 | RH Vis 15 | 1.5981 | 0.4173 | [0.771, 2.425] | 3.8301 | 110 | < 0.001 | 0.00327 |
| PsiConnect | 5-HTT | 138 | RH SomMot 7 | 1.5819 | 0.5347 | [0.522, 2.641] | 2.9585 | 110 | 0.00379 | 0.017 |
| PsiConnect | 5-HTT | 151 | RH DorsAttn Post 1 | 1.0850 | 0.4057 | [0.281, 1.889] | 2.6742 | 110 | 0.00863 | 0.0291 |
| PsiConnect | 5-HTT | 156 | RH DorsAttn Post 6 | 1.8793 | 0.4812 | [0.926, 2.833] | 3.9055 | 110 | < 0.001 | 0.00319 |
| PsiConnect | 5-HTT | 158 | RH DorsAttn Post 8 | 1.4738 | 0.3656 | [0.749, 2.198] | 4.0313 | 110 | < 0.001 | 0.00303 |
| PsiConnect | 5-HTT | 159 | RH DorsAttn Post 9 | 1.6260 | 0.4721 | [0.691, 2.562] | 3.4445 | 110 | < 0.001 | 0.00729 |
| PsiConnect | 5-HTT | 173 | RH SalVentAttn Med 2 | 0.6889 | 0.2716 | [0.151, 1.227] | 2.5361 | 110 | 0.0126 | 0.0387 |
| PsiConnect | 5-HTT | 183 | RH Cont Par 3 | 1.6450 | 0.3206 | [1.010, 2.280] | 5.1311 | 110 | < 0.001 | < 0.001 |
| PsiConnect | 5-HTT | 198 | RH Default Par 1 | 0.7597 | 0.2807 | [0.203, 1.316] | 2.7066 | 110 | 0.00788 | 0.0279 |
| PsiConnect | 5-HTT | 200 | RH Default Par 3 | 1.1104 | 0.3537 | [0.409, 1.811] | 3.1389 | 110 | 0.00218 | 0.0127 |
| PsiConnect | 5-HTT | 214 | RH Default pCunPCC 1 | 1.4328 | 0.5051 | [0.432, 2.434] | 2.8365 | 110 | 0.00543 | 0.0209 |
| PsiConnect | 5-HTT | 215 | RH Default pCunPCC 2 | 0.9448 | 0.3500 | [0.251, 1.638] | 2.6998 | 110 | 0.00803 | 0.028 |
| PsiConnect | 5-HTT | 216 | RH Default pCunPCC 3 | 1.6332 | 0.4259 | [0.789, 2.477] | 3.8350 | 110 | < 0.001 | 0.00327 |
| PPFM | 5-HT1B | 47 | LH DorsAttn Post 1 | 3.2399 | 0.7004 | [1.805, 4.675] | 4.6255 | 28 | < 0.001 | 0.00834 |
| PPFM | 5-HT1B | 118 | RH Vis 2 | 3.3633 | 0.6707 | [1.989, 4.737] | 5.0146 | 28 | < 0.001 | 0.00576 |

#### Supplementary Table S6. Cross-cohort cortical spatial correspondence

The PsiConnect PSIL-minus-Baseline map is the common comparison. Each correlation used 200 cortical parcels and 10,000 hemisphere-preserving spin permutations with Hungarian parcel matching. The P values are two-sided and were adjusted across the four PET targets separately for the psilocybin and methylphenidate comparisons using BH-FDR.

| Target | PPFM comparison | r | Spin P | BH q |
| --- | --- | --- | --- | --- |
| 5-HT2A | PSIL−BL | 0.553 | < 0.001 | < 0.001 |
| 5-HT2A | MTP−BL | 0.067 | 0.621 | 0.621 |
| 5-HT1A | PSIL−BL | 0.163 | 0.203 | 0.27 |
| 5-HT1A | MTP−BL | 0.594 | 0.004 | 0.016 |
| 5-HT1B | PSIL−BL | 0.655 | < 0.001 | < 0.001 |
| 5-HT1B | MTP−BL | 0.176 | 0.216 | 0.289 |
| 5-HTT | PSIL−BL | −0.022 | 0.909 | 0.909 |
| 5-HTT | MTP−BL | 0.278 | 0.0199 | 0.0398 |

#### Supplementary Table S7. Difference in cross-cohort correspondence

$\Delta r$ is the PsiConnect–PPFM cortical correlation for psilocybin minus the corresponding correlation for PPFM methylphenidate. All maps are baseline-referenced. Paired rotations were used. One-sided and two-sided P values were separately adjusted across the four targets using the Benjamini–Hochberg procedure.

| Target | $\Delta r$ | One-sided P | One-sided q | Two-sided P | Two-sided q |
| --- | --- | --- | --- | --- | --- |
| 5-HT2A | 0.486 | < 0.001 | < 0.001 | < 0.001 | < 0.001 |
| 5-HT1A | −0.431 | 0.983 | 0.983 | 0.103 | 0.138 |
| 5-HT1B | 0.479 | < 0.001 | 0.0012 | < 0.001 | 0.0012 |
| 5-HTT | −0.301 | 0.872 | 0.983 | 0.246 | 0.246 |

### Supplementary Table S8. Significant correlations with functional topics after FWE correction

All 17 FWE-significant target–topic associations are shown, involving 14 distinct Functional topics. Two-sided FWE-corrected P values use the maximum absolute correlation across 104 Functional topics in 10,000 spin permutations for each PET target. The eight representative topics shown in Supplementary Figure S2 had the largest absolute correlation among significant topics for each target and direction.

| Target | Topic | Topic label | r | $P_{FWE}$ | Direction | Representative |
| --- | --- | --- | --- | --- | --- | --- |
| 5-HT2A | T012 | moral / people / violations | −0.442 | 0.0334 | Negative | No |
| 5-HT2A | T026 | verbal / creativity / intelligence | −0.463 | 0.0146 | Negative | Yes |
| 5-HT2A | T107 | judgment / verb / noun | −0.447 | 0.0287 | Negative | No |
| 5-HT2A | T111 | force / chronic / tbi | 0.442 | 0.0333 | Positive | Yes |
| 5-HT1A | T041 | rating / empathy / scale | −0.596 | 0.029 | Negative | Yes |
| 5-HT1A | T072 | visual / process / fusiform gyrus | 0.622 | 0.0146 | Positive | No |
| 5-HT1A | T147 | regulation / emotion regulation / reappraisal | −0.588 | 0.0373 | Negative | No |
| 5-HT1A | T157 | object / loc / image | 0.647 | 0.0071 | Positive | No |
| 5-HT1A | T183 | visual / fixation / orientation | 0.697 | $< 0.001$ | Positive | Yes |
| 5-HT1A | T187 | spatial / shape / visuospatial | 0.596 | 0.0296 | Positive | No |
| 5-HT1B | T027 | error / dacc / correct | −0.461 | 0.0346 | Negative | No |
| 5-HT1B | T075 | inhibition / response inhibition / nogo | −0.530 | 0.0031 | Negative | Yes |
| 5-HT1B | T169 | scene / ppa / image | 0.458 | 0.0375 | Positive | Yes |
| 5-HTT | T072 | visual / process / fusiform gyrus | 0.645 | 0.0027 | Positive | Yes |
| 5-HTT | T095 | pain / painful / rating | −0.653 | 0.002 | Negative | Yes |
| 5-HTT | T157 | object / loc / image | 0.636 | 0.0036 | Positive | No |
| 5-HTT | T183 | visual / fixation / orientation | 0.596 | 0.0264 | Positive | No |

#### Supplementary Table S9. Regional associations with subjective experience by target and measure

All 40 behaviour-by-target families are shown. Each analysis included participants with available scores on the relevant measure. Positive and negative counts include regions with BH-FDR-adjusted $q < 0.05$ across 216 ROIs within each measure and target. Boundary counts are fits with random-intercept variance below $10^{-10}$.

| Behavior | Target | n | Scans | Tests | Positive | Negative | Total | Boundary |
| --- | --- | --- | --- | --- | --- | --- | --- | --- |
| MEQ30 Total | 5-HT2A | 57 | 114 | 216 | 0 | 0 | 0 | 10 |
| MEQ30 Total | 5-HT1A | 57 | 114 | 216 | 0 | 0 | 0 | 2 |
| MEQ30 Total | 5-HT1B | 57 | 114 | 216 | 0 | 0 | 0 | 1 |
| MEQ30 Total | 5-HTT | 57 | 114 | 216 | 0 | 0 | 0 | 3 |
| Mystical experience | 5-HT2A | 57 | 114 | 216 | 0 | 0 | 0 | 10 |
| Mystical experience | 5-HT1A | 57 | 114 | 216 | 0 | 0 | 0 | 2 |
| Mystical experience | 5-HT1B | 57 | 114 | 216 | 0 | 0 | 0 | 1 |
| Mystical experience | 5-HTT | 57 | 114 | 216 | 0 | 0 | 0 | 1 |
| Positive mood | 5-HT2A | 57 | 114 | 216 | 0 | 0 | 0 | 11 |
| Positive mood | 5-HT1A | 57 | 114 | 216 | 0 | 0 | 0 | 3 |
| Positive mood | 5-HT1B | 57 | 114 | 216 | 0 | 0 | 0 | 3 |
| Positive mood | 5-HTT | 57 | 114 | 216 | 0 | 0 | 0 | 3 |
| Transcendence of time and space | 5-HT2A | 57 | 114 | 216 | 0 | 0 | 0 | 9 |
| Transcendence of time and space | 5-HT1A | 57 | 114 | 216 | 0 | 0 | 0 | 3 |
| Transcendence of time and space | 5-HT1B | 57 | 114 | 216 | 0 | 0 | 0 | 1 |
| Transcendence of time and space | 5-HTT | 57 | 114 | 216 | 0 | 0 | 0 | 1 |
| Ineffability | 5-HT2A | 57 | 114 | 216 | 0 | 0 | 0 | 8 |
| Ineffability | 5-HT1A | 57 | 114 | 216 | 0 | 0 | 0 | 3 |
| Ineffability | 5-HT1B | 57 | 114 | 216 | 0 | 0 | 0 | 1 |
| Ineffability | 5-HTT | 57 | 114 | 216 | 3 | 0 | 3 | 3 |
| Oceanic Boundlessness | 5-HT2A | 55 | 110 | 216 | 0 | 0 | 0 | 9 |
| Oceanic Boundlessness | 5-HT1A | 55 | 110 | 216 | 0 | 0 | 0 | 7 |
| Oceanic Boundlessness | 5-HT1B | 55 | 110 | 216 | 0 | 0 | 0 | 3 |
| Oceanic Boundlessness | 5-HTT | 55 | 110 | 216 | 0 | 0 | 0 | 1 |
| Anxious Ego Dissolution | 5-HT2A | 52 | 104 | 216 | 39 | 0 | 39 | 8 |
| Anxious Ego Dissolution | 5-HT1A | 52 | 104 | 216 | 0 | 0 | 0 | 5 |
| Anxious Ego Dissolution | 5-HT1B | 52 | 104 | 216 | 0 | 0 | 0 | 3 |
| Anxious Ego Dissolution | 5-HTT | 52 | 104 | 216 | 0 | 0 | 0 | 3 |

| Behavior | Target | n | Scans | Tests | Positive | Negative | Total | Boundary |
|---|---|---|---|---|---|---|---|---|
| Visionary Restructuralization | 5-HT2A | 56 | 112 | 216 | 0 | 0 | 0 | 11 |
| Visionary Restructuralization | 5-HT1A | 56 | 112 | 216 | 0 | 0 | 0 | 6 |
| Visionary Restructuralization | 5-HT1B | 56 | 112 | 216 | 0 | 0 | 0 | 5 |
| Visionary Restructuralization | 5-HTT | 56 | 112 | 216 | 0 | 0 | 0 | 4 |
| Auditory Alterations | 5-HT2A | 52 | 104 | 216 | 0 | 0 | 0 | 15 |
| Auditory Alterations | 5-HT1A | 52 | 104 | 216 | 0 | 0 | 0 | 5 |
| Auditory Alterations | 5-HT1B | 52 | 104 | 216 | 0 | 0 | 0 | 3 |
| Auditory Alterations | 5-HTT | 52 | 104 | 216 | 0 | 0 | 0 | 3 |
| Vigilance Reduction | 5-HT2A | 56 | 112 | 216 | 0 | 0 | 0 | 10 |
| Vigilance Reduction | 5-HT1A | 56 | 112 | 216 | 0 | 0 | 0 | 3 |
| Vigilance Reduction | 5-HT1B | 56 | 112 | 216 | 0 | 0 | 0 | 1 |
| Vigilance Reduction | 5-HTT | 56 | 112 | 216 | 0 | 0 | 0 | 2 |

### Supplementary Table S10. Significant condition-by-score interactions

All 42 significant interactions are shown, spanning 41 distinct regions. Beta is the condition-by-score interaction per point on the 0–100 scale. CI is the two-sided 95% interval. q is the Benjamini–Hochberg-adjusted P value across 216 ROIs within each questionnaire measure and PET target. The last column identifies the corresponding participant scatter plot in Supplementary Figures S4–S9.

| Behavior | Target | ROI and atlas label | n | Beta | SE | 95% CI | P | q | Figure panel |
|---|---|---|---|---|---|---|---|---|---|
| Ineffability | 5-HTT | P82 LH Cont PFCl 1 | 57 | 0.0417 | 0.0116 | [0.019, 0.065] | < 0.001 | 0.0379 | S4a |
| Ineffability | 5-HTT | P179 RH Limbic TempPole 2 | 57 | 0.0185 | 0.0049 | [0.009, 0.028] | < 0.001 | 0.0379 | S4b |
| Ineffability | 5-HTT | P202 RH Default Temp 2 | 57 | 0.0253 | 0.0071 | [0.011, 0.039] | < 0.001 | 0.0379 | S4c |
| Anxious Ego Dissolution | 5-HT2A | P3 pTHA-rh | 52 | 0.0369 | 0.0114 | [0.014, 0.060] | 0.00168 | 0.0242 | S5a |
| Anxious Ego Dissolution | 5-HT2A | P18 LH Vis 2 | 52 | 0.0653 | 0.0214 | [0.023, 0.108] | 0.00296 | 0.0359 | S5b |
| Anxious Ego Dissolution | 5-HT2A | P22 LH Vis 6 | 52 | 0.0698 | 0.0249 | [0.020, 0.119] | 0.0061 | 0.0429 | S5c |
| Anxious Ego Dissolution | 5-HT2A | P23 LH Vis 7 | 52 | 0.0640 | 0.0217 | [0.021, 0.107] | 0.00403 | 0.0376 | S5d |
| Anxious Ego Dissolution | 5-HT2A | P38 LH SomMot 8 | 52 | 0.0498 | 0.0183 | [0.013, 0.086] | 0.00773 | 0.0456 | S5e |
| Anxious Ego Dissolution | 5-HT2A | P39 LH SomMot 9 | 52 | 0.0886 | 0.0218 | [0.045, 0.132] | < 0.001 | 0.0114 | S5f |
| Anxious Ego Dissolution | 5-HT2A | P40 LH SomMot 10 | 52 | 0.0806 | 0.0227 | [0.035, 0.126] | < 0.001 | 0.0148 | S5g |
| Anxious Ego Dissolution | 5-HT2A | P41 LH SomMot 11 | 52 | 0.0484 | 0.0167 | [0.015, 0.082] | 0.0047 | 0.0376 | S5h |
| Anxious Ego Dissolution | 5-HT2A | P42 LH SomMot 12 | 52 | 0.0674 | 0.0178 | [0.032, 0.103] | < 0.001 | 0.0114 | S6a |
| Anxious Ego Dissolution | 5-HT2A | P43 LH SomMot 13 | 52 | 0.0855 | 0.0241 | [0.038, 0.133] | < 0.001 | 0.0148 | S6b |
| Anxious Ego Dissolution | 5-HT2A | P44 LH SomMot 14 | 52 | 0.0406 | 0.0117 | [0.017, 0.064] | < 0.001 | 0.0154 | S6c |
| Anxious Ego Dissolution | 5-HT2A | P45 LH SomMot 15 | 52 | 0.0549 | 0.0190 | [0.017, 0.093] | 0.00468 | 0.0376 | S6d |
| Anxious Ego Dissolution | 5-HT2A | P46 LH SomMot 16 | 52 | 0.0496 | 0.0179 | [0.014, 0.085] | 0.00681 | 0.0446 | S6e |
| Anxious Ego Dissolution | 5-HT2A | P56 LH DorsAttn Post 10 | 52 | 0.0547 | 0.0142 | [0.026, 0.083] | < 0.001 | 0.0114 | S6f |
| Anxious Ego Dissolution | 5-HT2A | P119 RH Vis 3 | 52 | 0.0484 | 0.0178 | [0.013, 0.084] | 0.00779 | 0.0456 | S6g |
| Anxious Ego Dissolution | 5-HT2A | P120 RH Vis 4 | 52 | 0.0703 | 0.0241 | [0.022, 0.118] | 0.00442 | 0.0376 | S6h |
| Anxious Ego Dissolution | 5-HT2A | P121 RH Vis 5 | 52 | 0.0588 | 0.0195 | [0.020, 0.098] | 0.00332 | 0.0359 | S7a |
| Anxious Ego Dissolution | 5-HT2A | P122 RH Vis 6 | 52 | 0.0726 | 0.0197 | [0.034, 0.112] | < 0.001 | 0.0114 | S7b |
| Anxious Ego Dissolution | 5-HT2A | P123 RH Vis 7 | 52 | 0.0890 | 0.0300 | [0.030, 0.148] | 0.00373 | 0.0376 | S7c |
| Anxious Ego Dissolution | 5-HT2A | P124 RH Vis 8 | 52 | 0.0477 | 0.0146 | [0.019, 0.077] | 0.00153 | 0.0242 | S7d |
| Anxious Ego Dissolution | 5-HT2A | P128 RH Vis 12 | 52 | 0.0471 | 0.0168 | [0.014, 0.081] | 0.00616 | 0.0429 | S7e |
| Anxious Ego Dissolution | 5-HT2A | P140 RH SomMot 9 | 52 | 0.0601 | 0.0160 | [0.028, 0.092] | < 0.001 | 0.0114 | S7f |
| Anxious Ego Dissolution | 5-HT2A | P142 RH SomMot 11 | 52 | 0.0618 | 0.0203 | [0.021, 0.102] | 0.00308 | 0.0359 | S7g |
| Anxious Ego Dissolution | 5-HT2A | P143 RH SomMot 12 | 52 | 0.0751 | 0.0262 | [0.023, 0.127] | 0.00511 | 0.0381 | S7h |

| Behavior | Target | ROI and atlas label | n | Beta | SE | 95% CI | P | q | Figure panel |
|---|---|---|---|---|---|---|---|---|---|
| Anxious Ego Dissolution | 5-HT2A | P144 RH SomMot 13 | 52 | 0.0742 | 0.0228 | [0.029, 0.119] | 0.00157 | 0.0242 | S8a |
| Anxious Ego Dissolution | 5-HT2A | P145 RH SomMot 14 | 52 | 0.0444 | 0.0143 | [0.016, 0.073] | 0.00252 | 0.034 | S8b |
| Anxious Ego Dissolution | 5-HT2A | P146 RH SomMot 15 | 52 | 0.0475 | 0.0136 | [0.020, 0.074] | < 0.001 | 0.0154 | S8c |
| Anxious Ego Dissolution | 5-HT2A | P147 RH SomMot 16 | 52 | 0.0292 | 0.0109 | [0.008, 0.051] | 0.00875 | 0.0492 | S8d |
| Anxious Ego Dissolution | 5-HT2A | P148 RH SomMot 17 | 52 | 0.0793 | 0.0201 | [0.039, 0.119] | < 0.001 | 0.0114 | S8e |
| Anxious Ego Dissolution | 5-HT2A | P149 RH SomMot 18 | 52 | 0.0685 | 0.0236 | [0.022, 0.115] | 0.00453 | 0.0376 | S8f |
| Anxious Ego Dissolution | 5-HT2A | P158 RH DorsAttn Post 8 | 52 | 0.0344 | 0.0114 | [0.012, 0.057] | 0.00321 | 0.0359 | S8g |
| Anxious Ego Dissolution | 5-HT2A | P159 RH DorsAttn Post 9 | 52 | 0.0562 | 0.0165 | [0.023, 0.089] | < 0.001 | 0.0173 | S8h |
| Anxious Ego Dissolution | 5-HT2A | P160 RH DorsAttn Post 10 | 52 | 0.0668 | 0.0179 | [0.031, 0.102] | < 0.001 | 0.0114 | S9a |
| Anxious Ego Dissolution | 5-HT2A | P161 RH DorsAttn FEF 1 | 52 | 0.0305 | 0.0104 | [0.010, 0.051] | 0.00424 | 0.0376 | S9b |
| Anxious Ego Dissolution | 5-HT2A | P184 RH Cont Temp 1 | 52 | 0.0319 | 0.0117 | [0.009, 0.055] | 0.00781 | 0.0456 | S9c |
| Anxious Ego Dissolution | 5-HT2A | P198 RH Default Par 1 | 52 | 0.0412 | 0.0144 | [0.013, 0.070] | 0.00509 | 0.0381 | S9d |
| Anxious Ego Dissolution | 5-HT2A | P202 RH Default Temp 2 | 52 | 0.0233 | 0.0087 | [0.006, 0.041] | 0.00888 | 0.0492 | S9e |
| Anxious Ego Dissolution | 5-HT2A | P205 RH Default Temp 5 | 52 | 0.0464 | 0.0168 | [0.013, 0.080] | 0.00681 | 0.0446 | S9f |
| Anxious Ego Dissolution | 5-HT2A | P211 RH Default PFCdPFCm 5 | 52 | 0.0334 | 0.0123 | [0.009, 0.058] | 0.0078 | 0.0456 | S9g |

### Supplementary Figure S1. Cross-target correlations, normative PET organization and PCA

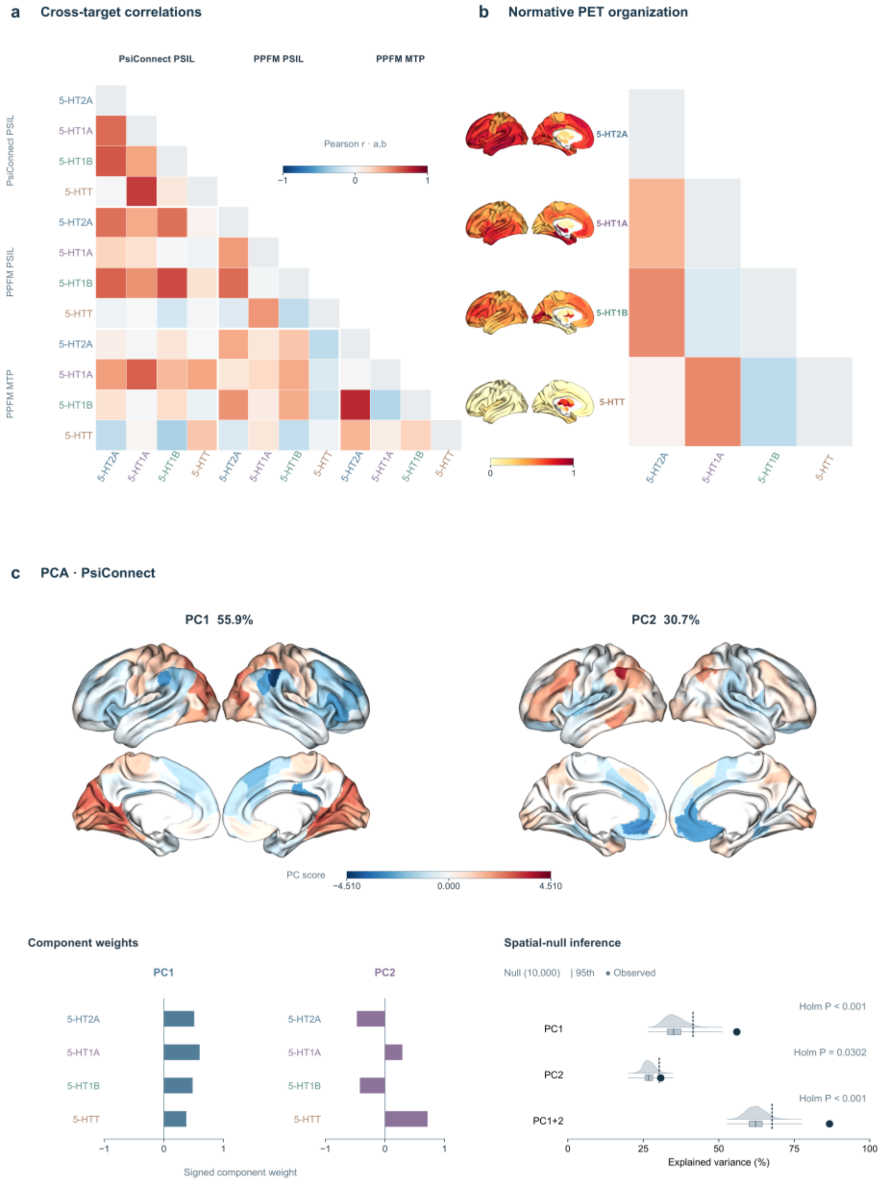


a, Lower-triangle Pearson correlations among 12 standardized drug-effect maps (d), ordered by four targets within PsiConnect psilocybin, PPFM psilocybin and PPFM methylphenidate. All drug contrasts are relative to baseline and use 200 Schaefer cortical parcels. b, Normative PET priors shown in left-hemisphere lateral and medial views, with their cortical 4 × 4 correlation matrix. The PET image scale is target-wise normalized prior intensity from 0 to 1. Matrices in a and b share a Pearson r scale from −1 to 1. Diagonal self-correlations ($r=1$) are masked for visualization. c, PCA of the four PsiConnect psilocybin-minus-baseline d maps after separate column-wise spatial z-standardization. PC1 and PC2 score maps use four cortical views and a common symmetric score scale. Warm and cool colours denote positive and negative scores. The signed component-weight bars describe each target’s coefficient in the component. Grey half-violin densities show the explained-variance distributions from 10,000 spatial-null permutations. Small boxes show the interquartile range, central ticks the median and thin horizontal extents the observed null minimum and maximum. Dashed vertical markers indicate null 95th percentiles, and dark points indicate observed explained variance. Empirical P values were Holm-corrected across PC1, PC2 and their sum. PCA used PsiConnect group-level maps from 57 paired participants.

### Supplementary Figure S2. Representative NeuroQuery LDA topic maps

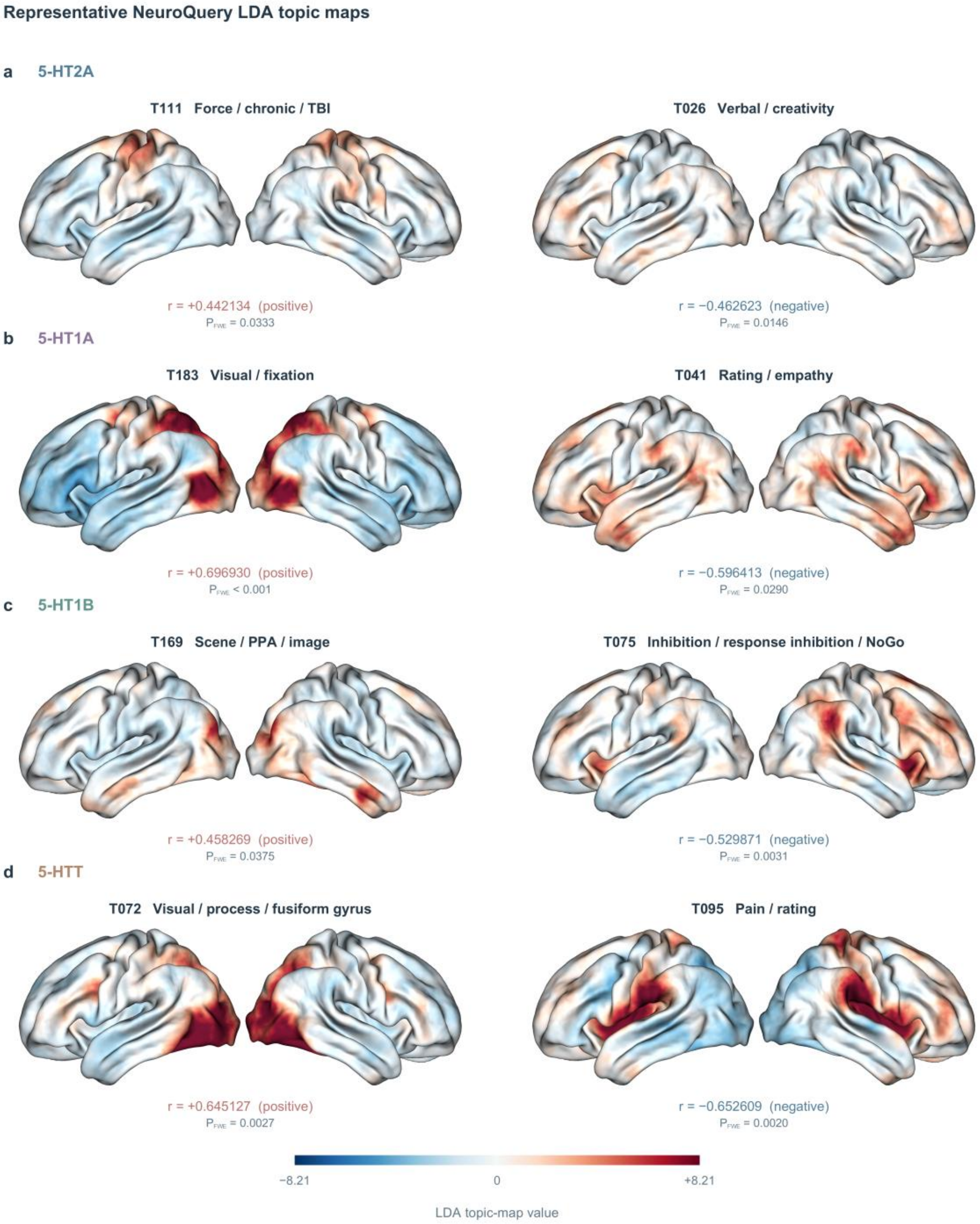



Representative topic maps were selected from the 17 significant correlations between the PsiConnect psilocybin-minus-baseline effect maps and the 104 Functional topics. For each target and correlation direction, the topic with the largest absolute Pearson correlation among significant associations is shown. a, 5-HT2A: T111 Force / chronic / TBI and T026 Verbal / creativity / intelligence. b, 5-HT1A: T183 Visual / fixation / orientation and T041 Rating / empathy / scale. c, 5-HT1B: T169 Scene / PPA / image and T075 Inhibition / response inhibition / NoGo. d, 5-HTT: T072 Visual / process / fusiform gyrus and T095 Pain / painful / rating. Each pair shows left- and right-hemisphere lateral views. The shared blue–white–red scale represents the original LDA topic-map values. Correlation labels and FWE-corrected P values refer to the corresponding PsiConnect effect map. FWE correction used 10,000 spin permutations across 104 Functional topics within each target.

### Supplementary Figure S3. Regional changes in 5-HT2A-enriched connectivity associated with MEQ30 total scores in PsiConnect (n = 57).

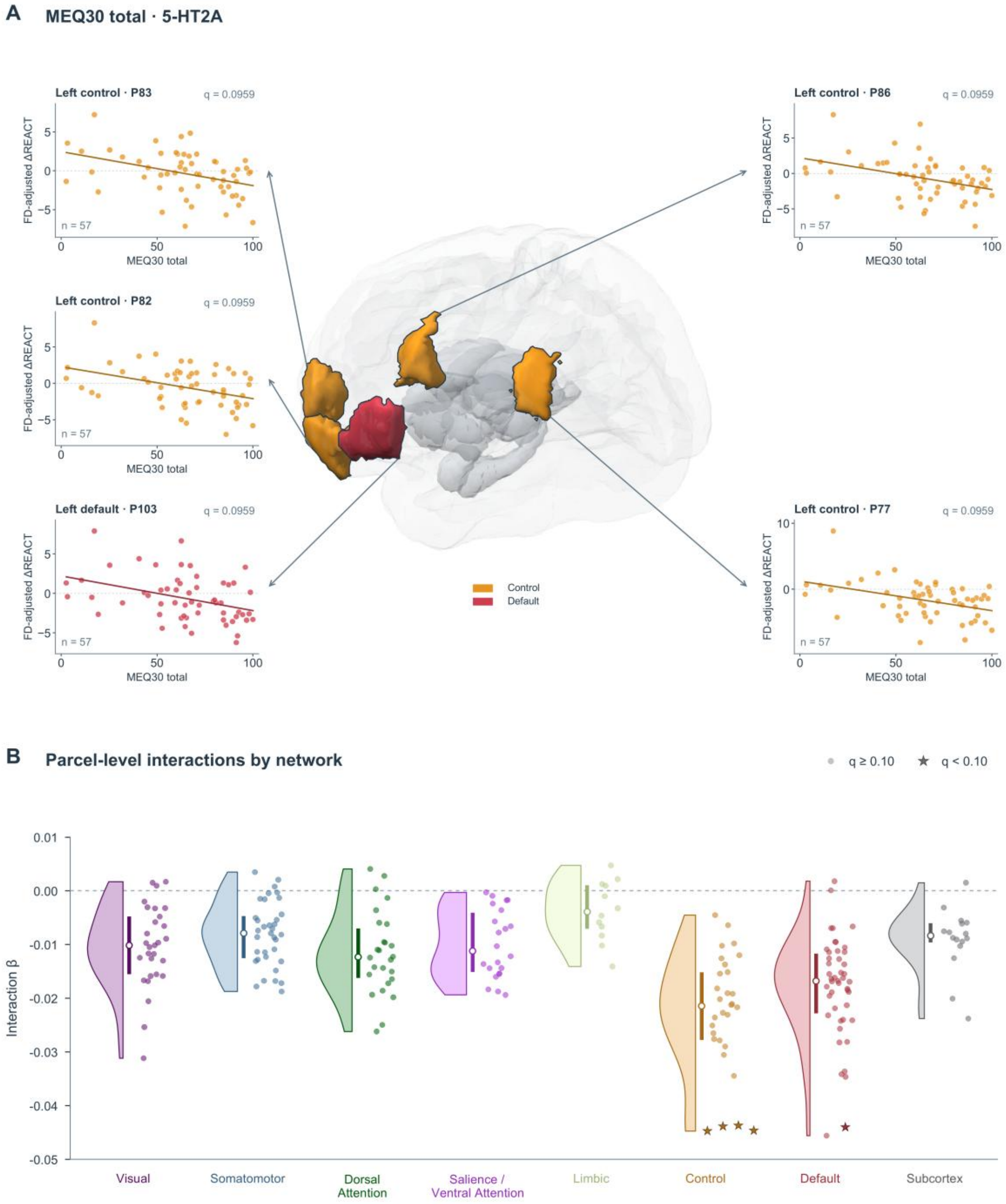



(A) The five negative condition-by-score interactions with within-target, within-measure BH-FDR $q < 0.10$ are shown at an exploratory threshold. Colours indicate network membership: four parcels in the control network (P77, P82, P83 and P86) and one in the default mode network (P103). Each scatter point represents a participant; axes show the 0–100 score and paired REACT change adjusted to the mean FD difference. Lines show the relationships implied by the fitted LME. (B) Half-violin distributions and points show interaction $\beta$ for all 216 parcels by network. Short bars and white points show interquartile ranges and medians. Stars mark the five parcel-level interactions with $q < 0.10$. Network summaries are descriptive.

### Supplementary Figure S4. Regional changes associated with Ineffability

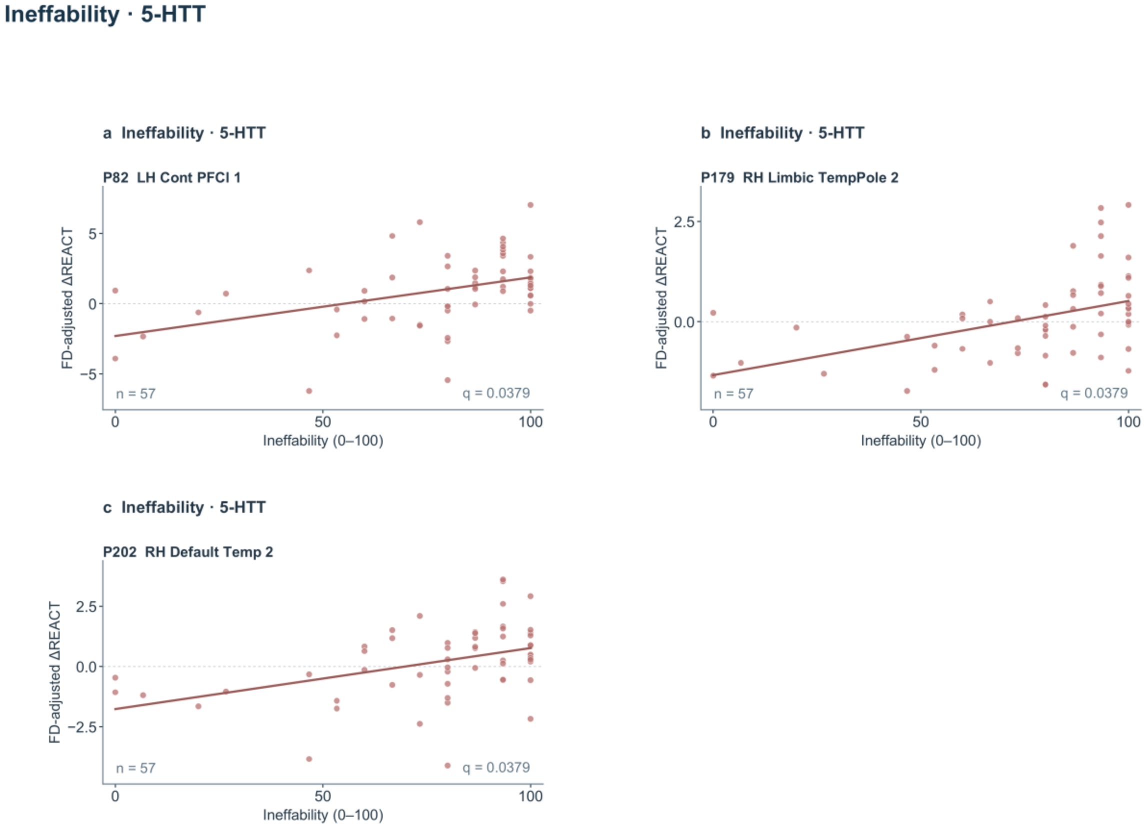


a, P82, b, P179, c, P202. All three positive Ineffability × 5-HTT interactions with within-216 BH-FDR $q < 0.05$ are shown ($n = 57$). Each point represents one participant. The horizontal axis shows the original 0–100 score; the vertical axis shows paired REACT change adjusted to the sample mean FD difference. Lines show the relationships implied by the fitted LME. q values are for the condition-by-score interaction within this PET target and measure.

### Supplementary Figure S5. Regional changes associated with Anxious Ego Dissolution Part A

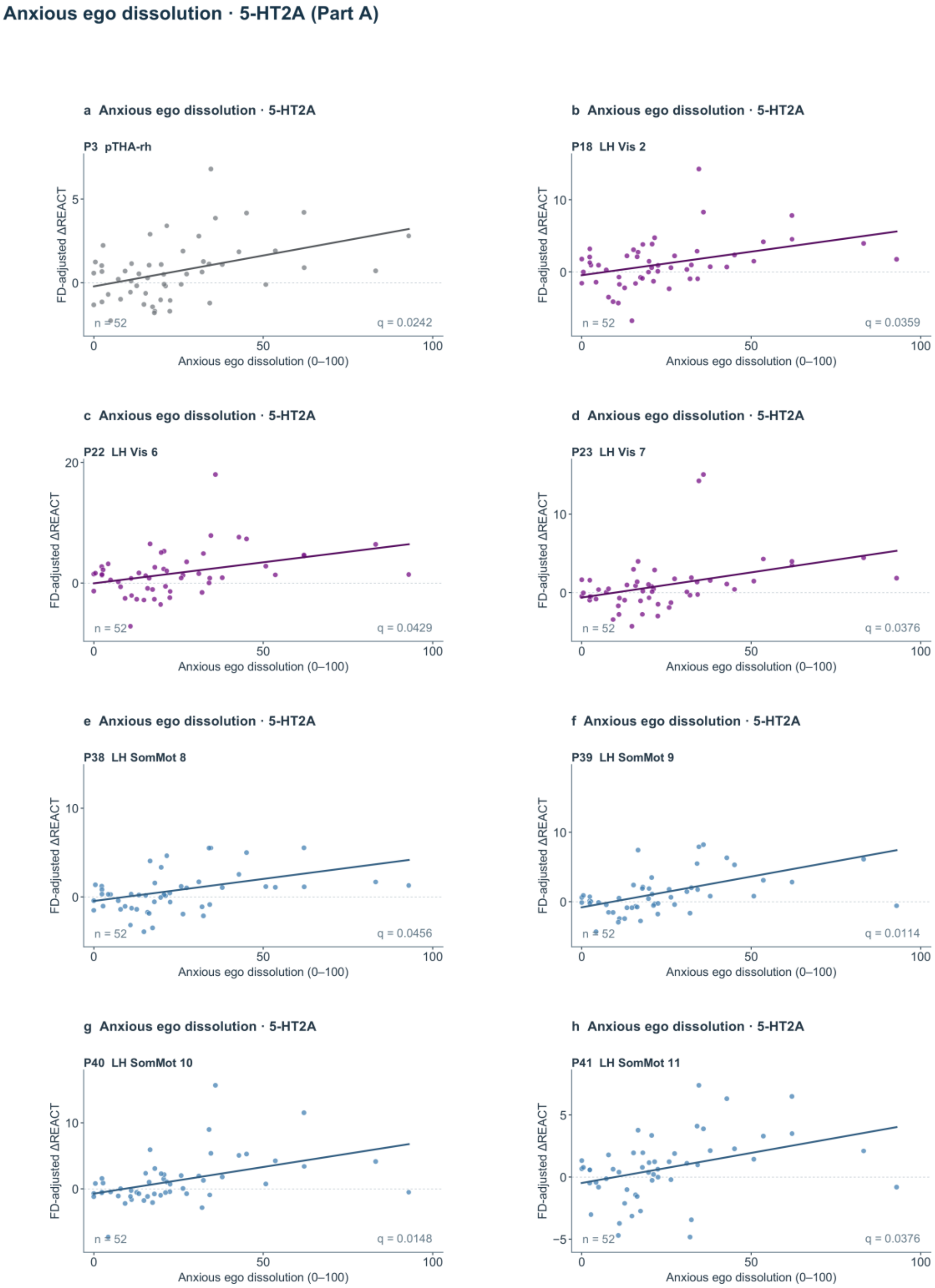



a, P3, b, P18, c, P22, d, P23, e, P38, f, P39, g, P40, h, P41. These panels show 8 of the 39 positive Anxious Ego Dissolution × 5-HT2A interactions with within-216 BH-FDR $q < 0.05$ ($n = 52$), ordered by 216-region ID across Figures S5–S9. Each point represents one participant. The axes show the original 0–100 score and paired REACT change adjusted to the sample mean FD difference. Lines show the relationships implied by the fitted LME. Colours indicate Yeo network membership, with Subcortex in grey. q values are parcel-level results within this target and measure.

### Supplementary Figure S6. Regional changes associated with Anxious Ego Dissolution Part B

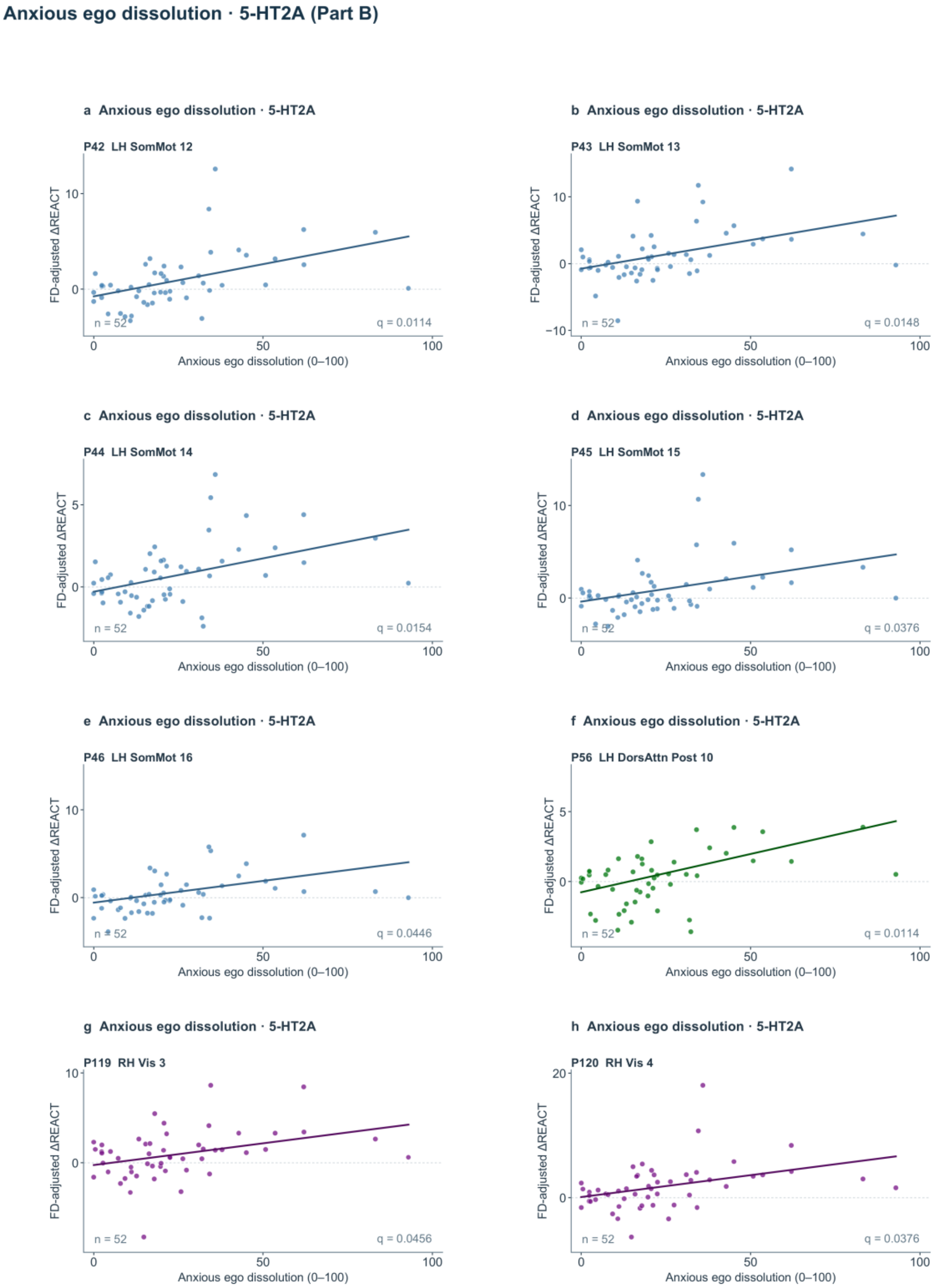


a, P42, b, P43, c, P44, d, P45, e, P46, f, P56, g, P119, h, P120. These panels show 8 of the 39 positive Anxious Ego Dissolution × 5-HT2A interactions with within-216 BH-FDR $q < 0.05$ ($n = 52$), ordered by 216-region ID across Figures S5–S9. Each point represents one participant. The axes show the original 0–100 score and paired REACT change adjusted to the sample mean FD difference. Lines show the relationships implied by the fitted LME. Colours indicate Yeo network membership, with Subcortex in grey. q values are parcel-level results within this target and measure.

### Supplementary Figure S7. Regional changes associated with Anxious Ego Dissolution Part C

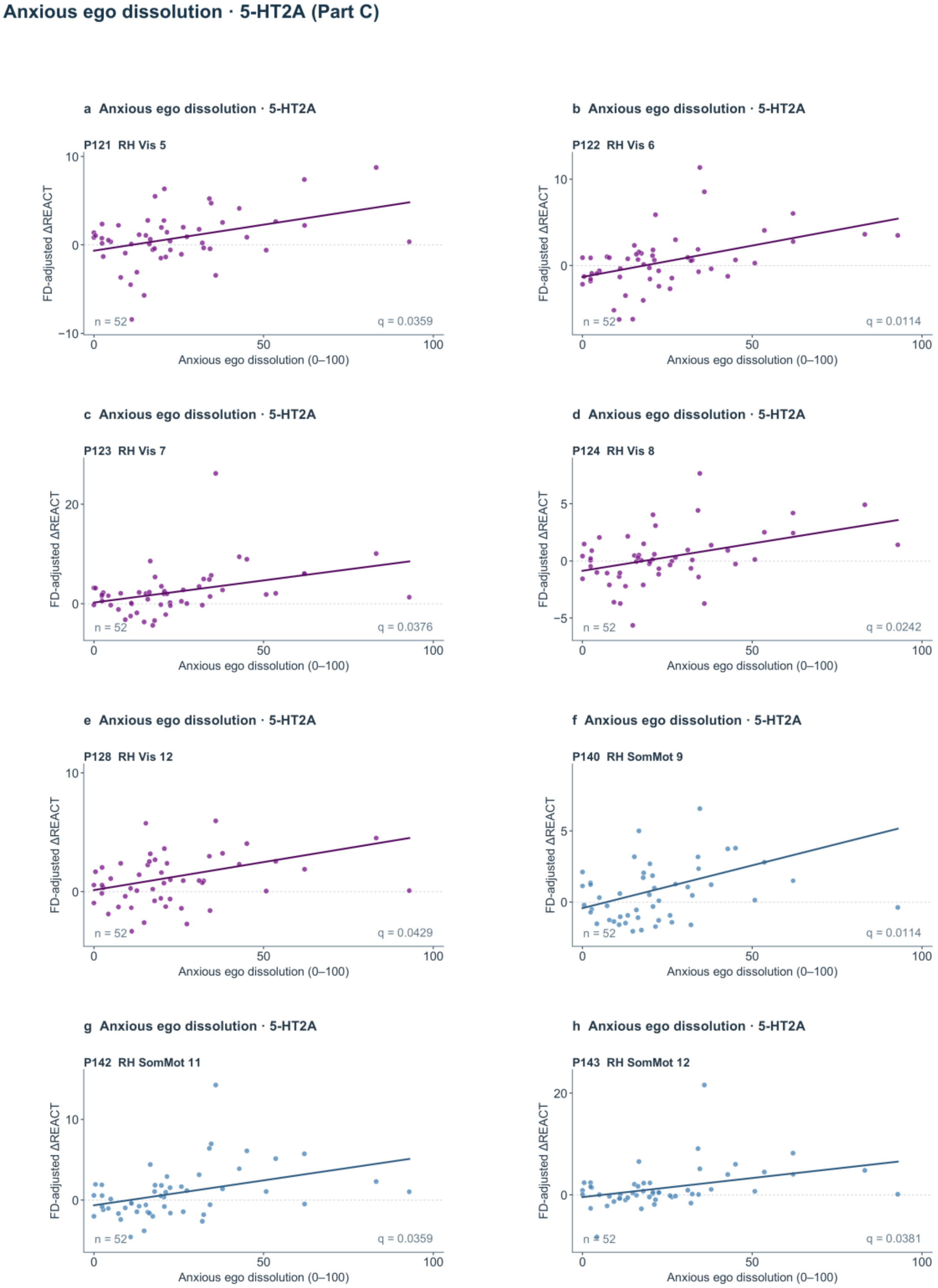


a, P121, b, P122, c, P123, d, P124, e, P128, f, P140, g, P142, h, P143. These panels show 8 of the 39 positive Anxious Ego Dissolution × 5-HT2A interactions with within-216 BH-FDR $q < 0.05$ ($n = 52$), ordered by 216-region ID across Figures S5–S9. Each point represents one participant. The axes show the original 0–100 score and paired REACT change adjusted to the sample mean FD difference. Lines show the relationships implied by the fitted LME. Colours indicate Yeo network membership, with Subcortex in grey. q values are parcel-level results within this target and measure.

### Supplementary Figure S8. Regional changes associated with Anxious Ego Dissolution Part D

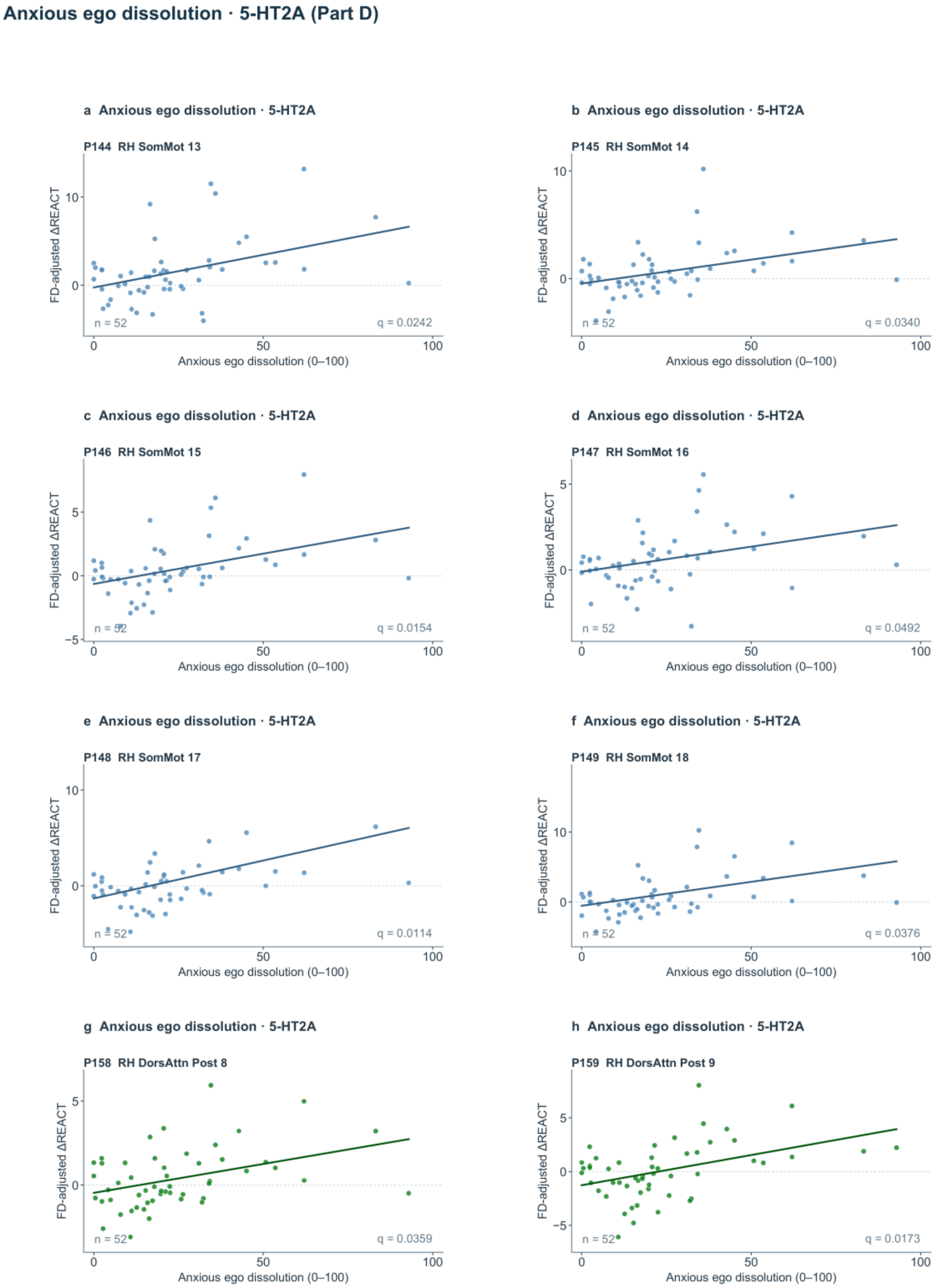


a, P144, b, P145, c, P146, d, P147, e, P148, f, P149, g, P158, h, P159. These panels show 8 of the 39 positive Anxious Ego Dissolution × 5-HT2A interactions with within-216 BH-FDR $q < 0.05$ ($n = 52$), ordered by 216-region ID across Figures S5–S9. Each point represents one participant. The axes show the original 0–100 score and paired REACT change adjusted to the sample mean FD difference. Lines show the relationships implied by the fitted LME. Colours indicate Yeo network membership, with Subcortex in grey. q values are parcel-level results within this target and measure.

### Supplementary Figure S9. Regional changes associated with Anxious Ego Dissolution Part E

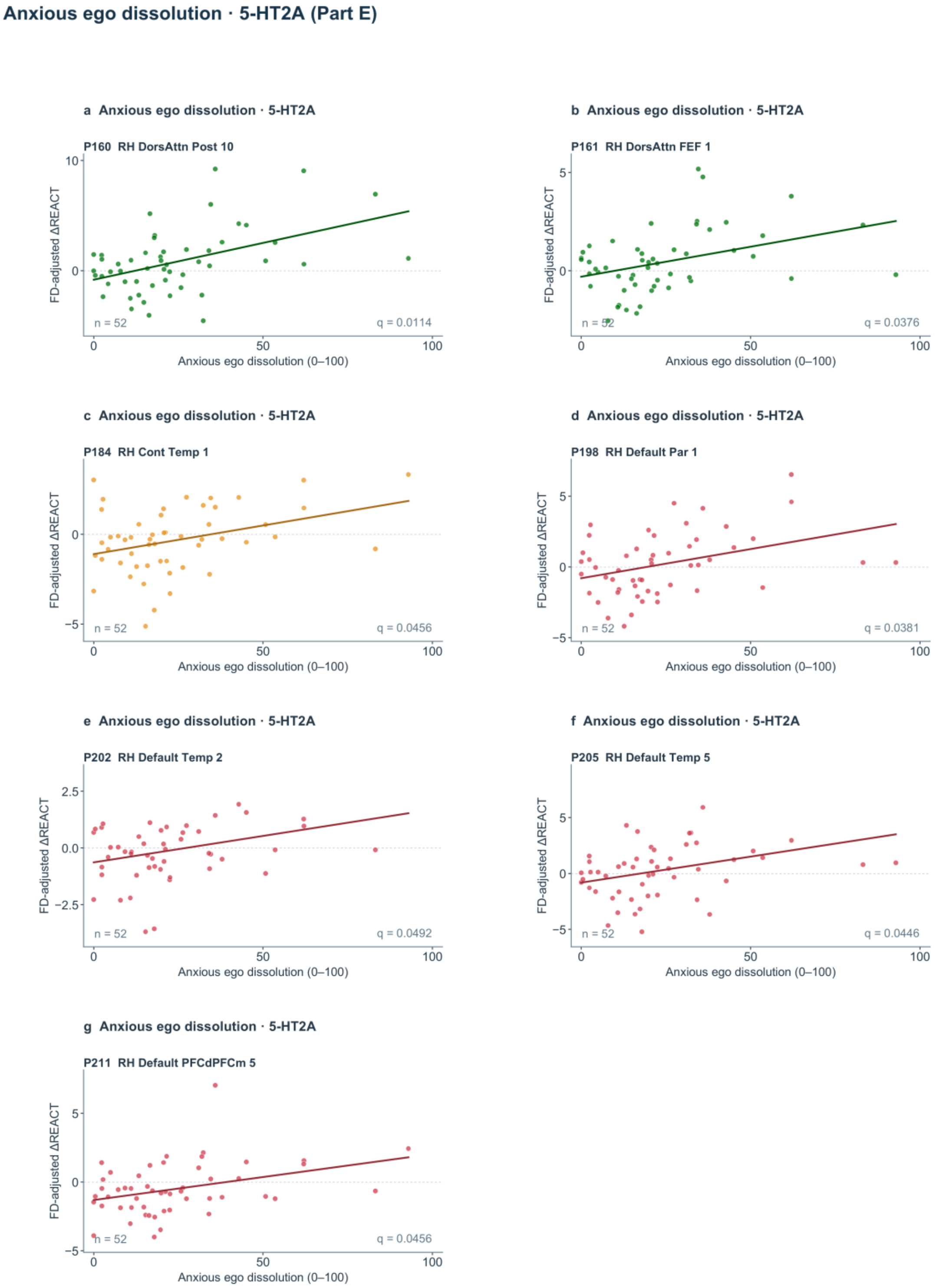


a, P160, b, P161, c, P184, d, P198, e, P202, f, P205, g, P211. These panels show 7 of the 39 positive Anxious Ego Dissolution × 5-HT2A interactions with within-216 BH-FDR $q < 0.05$ ($n = 52$), ordered by 216-region ID across Figures S5–S9. Each point represents one participant. The axes show the original 0–100 score and paired REACT change adjusted to the sample mean FD difference. Lines show the relationships implied by the fitted LME. Colours indicate Yeo network membership, with Subcortex in grey. q values are parcel-level results within this target and measure.
